# Integrin receptors evolve promiscuity by enhancing avidity beyond entrenched interfaces

**DOI:** 10.64898/2026.12.07.772027

**Authors:** Jeremy A. Hollis, Zeqi Wang, Rachel Werther, Anthony Kemp, Harmit S. Malik, Melody G. Campbell

## Abstract

Cell-surface receptor families vary from exquisitely ligand-specific to strikingly promiscuous. Here, we studied the basis of this divergence in integrin receptors. Phylogenetic analyses revealed that promiscuous α-integrins evolved recently under positive selection at the ligand-binding surface. Deep mutational scanning (DMS) of specific integrin αLβ2 (LFA-1) binding ICAM-1 identified a fragile, entrenched interface constrained by hydrophobic contacts and a distal allosteric relay held at an affinity minimum. DMS of promiscuous integrin αMβ2 (Mac-1) binding complement C3d, toxin Leukocidin GH, or hookworm protein NIF revealed an intact shared core interface, with peripheral surfaces enabling ligand specialization. CryoEM structures of αMβ2 bound to itself, NIF, or host iC3b revealed interactions beyond canonical interfaces. Thus, instead of simply optimizing shared interfaces, integrins gained promiscuity through avidity at non-canonical interfaces.

## Introduction

Cell surface receptors must discriminate among a diverse array of extracellular signals to translate environmental cues into appropriate cellular responses. Many receptor families, including chemokine receptors, olfactory receptors, and integrins, distribute the vast task of recognizing different ligands among paralogs with distinct specificities^1^. Paralogs of a single receptor family range from being exquisitely specific for a single ligand to promiscuously recognizing a broad repertoire of ligands. Promiscuity could arise in at least three ways: by degrading a shared interface until it tolerates many partners, by conformational plasticity that remodels one interface for each ligand, or by recruiting surfaces outside the canonical site^2,3^. Distinguishing among these requires comparing closely related receptors that differ in specificity. Here, we investigate this question by comparing highly specific versus promiscuous αI domain–containing integrins.

α/β heterodimeric integrins are a diverse family of cell surface receptors, a subset of which recognize proteinaceous ligands using a distal “I” or “inserted” domain in their α subunit^1,4^. The I domain arose through a single evolutionary insertion of a von Willebrand Factor A (vWFA) family domain into an ancient integrin gene in the last common ancestor of chordates and tunicates^5,6^. This insertion fundamentally altered the ligand-binding capabilities of integrins that contain it. Ancestral integrins lacking this domain largely recognize ligands containing a tripeptide RGD (Arg-Gly-Asp) or RGD-like motif that bridges the α and β subunits^7^. In contrast, integrins with the I domain recognize diverse ligands, unrelated in structure and sequence, which bind directly to the I domain. Across all I domains, ligand binding completes a conserved ion coordination sphere (metal ion-dependent adhesion site, or MIDAS), which propagates conformational change through a structurally labile C-terminal region to drive allosteric activation and downstream signaling (Fig. S1A)^8–10^. Ligand binding thereby shifts the domain from a low-affinity ‘closed’ state toward high-affinity ‘open’ states.

I domains diverge sharply in their ligand specificity despite sharing a recent common ancestor. Some, such as αL, are highly specific for one or a few cognate ligands, whereas others, like αM, are strikingly promiscuous and bind multiple, diverse ligands^11,12^. How this divergence arose, and what molecular rules enable a single small domain to recognize such a broad range of ligands, remain unknown.

To address this, we combined three approaches: phylogenetics, to define the evolutionary origins and trajectories of α-integrins; deep mutational scanning (DMS), to measure the binding constraints that different ligands impose on specific versus promiscuous integrins; and cryogenic electron microscopy (cryoEM), to visualize how a promiscuous integrin engages structurally unrelated partners. We focused on two β2 integrins central to immunity: the specific αLβ2 (LFA-1, CD11a/CD18), which binds primarily to the cellular adhesion molecule ICAM-1^13^, and the promiscuous αMβ2 (Mac-1, CD11b/CD18, CR3), which engages a diverse array of host and pathogen ligands that modulate immune behavior^14^. Phylogenetic analyses placed the promiscuous α-integrins in a single clade that arose recently and evolved under recurrent positive selection at the ligand-binding surface. DMS revealed that αLβ2’s specificity rests on a mutationally fragile, evolutionarily entrenched interface. Unexpectedly, we found that αMβ2’s interface is similarly optimized for its own ligands; its promiscuity instead rests on a shared, charged core, peripheral surfaces that permit ligand specialization, conformational flexibility, and interactions beyond the I domain, which are revealed by cryoEM analyses. Our studies thus reveal how distinct selective pressures give rise to either specificity or promiscuity within closely related protein domains and identify separable surfaces that could be targeted to modulate individual integrin-ligand pairs.

## Results

### Specific and promiscuous integrins have distinct evolutionary histories

The insertion of the I domain into α integrins occurred in the common ancestor of chordates and tunicates^5,6^. It gave rise to two subgroups of I domain-containing α subunits in chordates: the collagen-binding subunits (α1, α2, α10, α11) and the leukocyte-expressed subunits (αE, αL, αM, αD, αX)^15^(Fig. 1A). Among these, the collagen-binding integrins as well as αE and αL are considered highly ligand-specific, whereas αM, αD, and αX bind many structurally diverse ligands^16,17^. To investigate their evolutionary origins, we reconstructed a maximum-likelihood phylogeny of the nine I domain–containing α subunit clades across diverse chordate species, from jawless fishes to mammals, and conducted bootstrap analyses (Fig. 1A). We used the tunicate I-domain–containing α-subunits as an outgroup to infer the branching order of the different chordate α integrins. The collagen-binding subunits (α1, α2, α10, α11) arose from a single common ancestor and are broadly conserved as orthologs within vertebrates, along with some poorly characterized subunits restricted to a few taxa. Similarly, we found that the leukocyte-expressed subunits (αE, αL, αM, αD, αX) also arose from a single common ancestor. Within this group, the αE and αL lineages branched off earliest into monophyletic groups, with strong support and topologies consistent with stable, vertically inherited orthologs maintained across vertebrate evolution.

**Figure 1.**
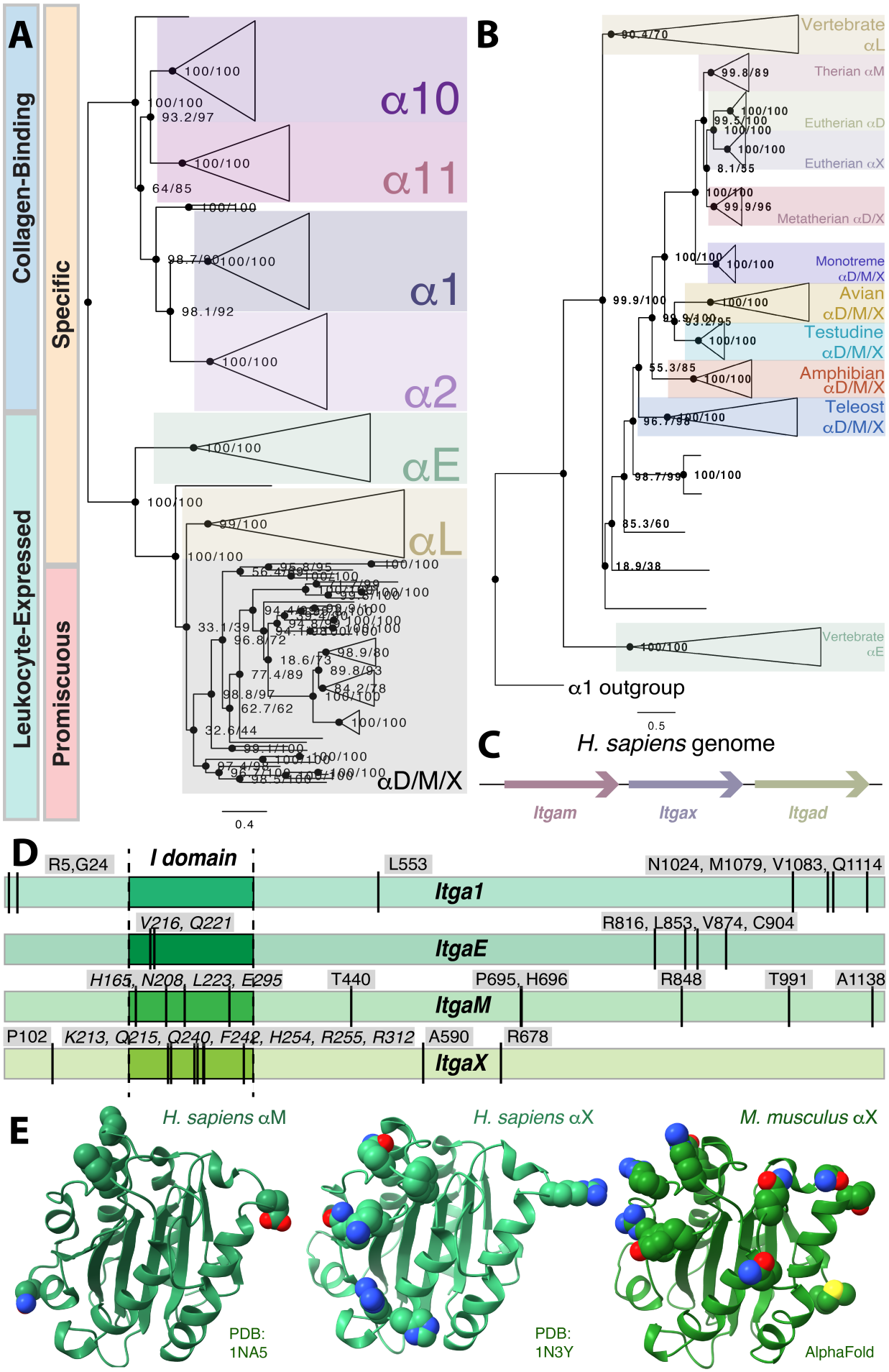
Diverging evolutionary trajectories of the integrin αI domain. **A.** A maximum-likelihood phylogenetic tree of chordate I domain-containing alpha subunit genes, rooted on tunicate I domain-containing α subunits (not shown), shows that the leukocyte-expressed αD, αM, and αX are evolutionarily young genes compared to those with high ligand specificity, such as the collagen receptors. Triangles denote collapsed clades of orthologs; node labels are SH-aLRT support (%) / ultrafast bootstrap support (%) from 1000 replicates. Scale bar, substitutions per site. **B.** A targeted phylogenetic analysis of representative leukocyte I domain-containing integrins, rooted on α1, shows repeated clade-specific expansions of the αD/M/X clade. Node labels and scale bar as in A. **C.** The genes encoding αD/M/X are arranged in tandem in the human genome, offering a possible route to rapid turnover via recombination. Arrows indicate transcriptional orientation. **D.** The genetic locations of codons under positive selection (BEB posterior probability > 0.9) in I domain-containing human integrin genes across 22 primate species. Residues in italics are contained in the I domain; dashed lines mark the I domain boundaries. Numbering follows the human protein. **E.** An atomic structural representation of the residues under positive selection on the primate αM (left), αX (center), and murine αX (right), shown as spheres colored by atom (carbon, green; nitrogen, blue; oxygen, red; sulfur, yellow), shows that surface-exposed residues largely around the top ligand-binding region are under pervasive adaptive pressure. Four of ten αM and seven of ten αX positively selected sites fall within the I domain. Structures are PDB 1NA5 (αM), 1N3Y (human αX), and an AlphaFold model (murine αX).

The promiscuous αM/D/X clade subsequently arose from within this leukocyte-expressed group. We identified one-to-one orthologs of αM, αD, and αX only in placental mammals, where these genes are arranged in tandem arrays (Fig. 1C, Fig. S2A). Such an arrangement promotes unequal crossing over; consistent with this, we found recently duplicated αM/D/X genes within this cluster in some placental mammals (Fig. S2B). Outside placental mammals, most major vertebrate lineages harbored independent, clade-specific duplications within the broader αM/D/X clade (Fig. 1B). These genes, which we refer to as αMDX genes, are not orthologs of the placental mammal αM/D/X genes but instead arose through recurrent, lineage-specific expansion and contraction of this gene set. Thus, whereas αE and αL are retained as stable orthologs across vertebrates, the αM/D/X clade is both derived within the leukocyte-expressed group and maintained by continual gene birth and death. We note that ligand promiscuity has been characterized only for the placental mammal αM, αD, and αX proteins; whether αMDX genes in other lineages are similarly promiscuous is unknown.

We next investigated the selective pressures that shaped the evolution of specific versus promiscuous forms of I domain-containing α-integrins in 22 primate species. Using codon-based models in PAML ^18^, we found an overall signature of purifying selection (amino-acid-preserving, dN/dS <1) on both specific and promiscuous I domain-containing α-integrins in primates (Fig. S2C). Despite this, a subset of residues evolved under positive selection in two specific (α1, αE) and two promiscuous (αM, αX) α-integrins (Fig. 1D). Many of the positively selected residues in αM (4/10) and αX (7/10) mapped to the solvent-exposed, ligand-proximal surface on the I domain (Fig. 1D-E), consistent with ligand engagement driving diversification, as seen in prior analyses of αM evolution^19^. We also found evidence of positive selection on the ligand-interacting I domain of αM and αX in rodents and in αM/D/X genes in cichlid teleost fish (Fig. S2C). In contrast, most positively selected residues in α1 (7/7) and αE (4/6) mapped outside the ligand-interacting I domain. We found no evidence for positive selection in the remaining α-integrins (α2, α10, α11, αL, αD), and no evidence of rapid genetic turnover in the vertebrate β integrin subunits (Fig. S2D).

Together, these analyses link I-domain integrin promiscuity to evolutionary instability. Ligand-specific receptors branched earliest within each subgroup and are retained as stable orthologs in vertebrate genomes, with purifying selection on ligand-interacting I domains. In contrast, promiscuous receptors are repeatedly derived and lost within the leukocyte-expressed group, and in αM and αX, have undergone diversifying selection in their ligand-binding I domains. Next, we investigated how these divergent evolutionary histories may have shaped I domain ligand binding.

### The specific integrin αL I domain occupies a narrow, fragile mutational landscape

To investigate ligand-binding affinity landscapes, we adapted a yeast display platform ^20^ to perform site-saturating mutagenesis ^21^ of the ligand-binding I domain, coupled with ligand titration experiments (Fig. S3A). This "TiteSeq" workflow is commonly used in antibody ^22^ and virus-receptor studies ^23^. By combining deep sequencing with Fluorescence-Activated Cell Sorting (FACS) of yeast according to their relative ligand-binding affinity, we can generate a complete mutational landscape of how each possible missense substitution in the I domain affects binding affinity for a given ligand.

To establish rules of integrin-ligand specificity, we began by performing the TiteSeq assay with the highly specific integrin αL and its principal cognate ligand ICAM-1, an interaction critical for both leukocyte extravasation and stabilization of the T cell synapse. ICAM-1 is the best characterized of a small set of homologous ICAMs that engage the same αL surface^16^, so its landscape reports on this interface generally. We generated a comprehensive site-saturating missense library ("deep mutational scan") for the αL I domain, recovering 100% of all possible missense substitutions with 0.885 correlation between biological replicates (Fig. S3B). Because conformational heterogeneity complicates affinity measurements of integrin ligands ^24^, we stabilized this domain in a ligand-binding open conformation using a previously characterized disulfide bond (Fig. S3C) ^25^. We ensured that the stabilized αL I domain was well expressed and bound to a ligand titration series after induction in an isogenic control yeast line (Fig. S3D-E).

Using this DMS library, we generated a normalized genotype-phenotype heatmap quantifying the effects of individual missense substitutions on αL binding to ICAM-1 (Fig. 2A, Fig. S3F-G) and a plot of average mutational scores per position (Fig. 2B). Several built-in controls validate the DMS dataset. First, mutations that disrupt the engineered disulfide bond at either cysteine residue universally decrease integrin-ligand affinity, as expected. Second, mutations in buried secondary-structure regions are largely deleterious, tracking variant effects predicted by AlphaMissense^26^ (Figure S3H). Third, our data recapitulate gain-of-affinity point mutations identified in previous studies^27^. Finally, to validate our findings in the yeast platform, we tested and confirmed the effects of representative mutations in a full-length, wild-type integrin αL background in mammalian cell culture via flow cytometry coupled to ligand binding (Fig. 2C) or integrin activation (Fig. 2D).

**Figure 2.**
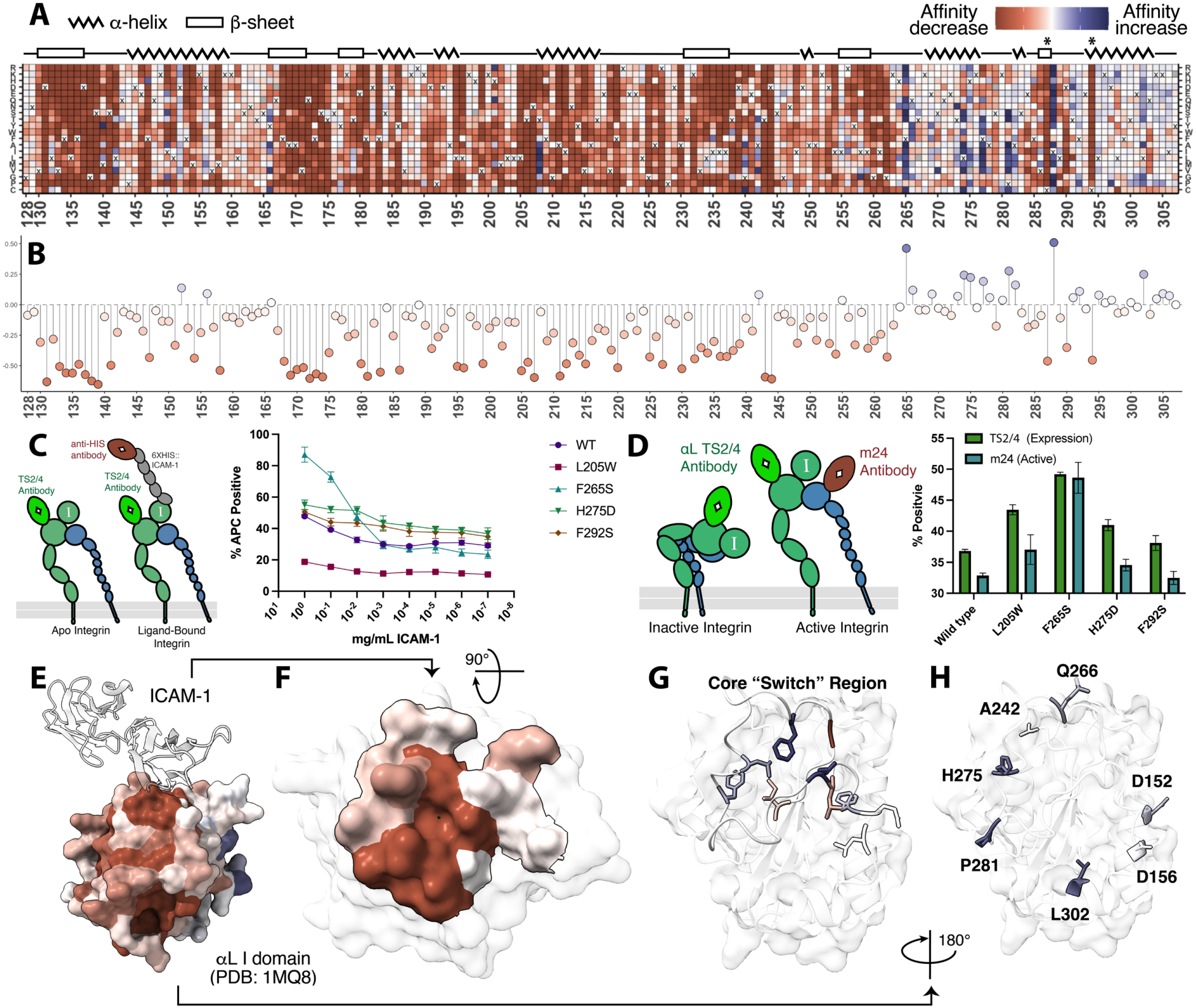
The αL:ICAM-1 interaction is mutationally fragile. **A.** A heatmap of the normalized effect of all single nonsynonymous mutations in the open-stabilized αL I domain on binding affinity to ICAM-1, from TiteSeq assays. Wildtype residues are indicated with an “x”; red indicates a decrease in affinity and blue an increase in affinity, on a scale normalized from −1 to 0 to +1 (corresponding to min, wildtype, max). Grey cells denote substitutions with insufficient read coverage. Rows are amino acids; columns are positions in the human αL numbering. Secondary structure is shown above; asterisks mark the engineered K287C/K294C disulfide positions. Data are from library 2; the independent replicate library is shown in Fig. S3G. **B.** A lollipop plot of the average mutational effect (mean normalized binding score across all 19 substitutions) on binding affinity to ICAM-1 at each position. **C.** Flow cytometry validation of the effects on ligand binding in select mutants within the context of the full integrin heterodimer expressed in ExpiCHO cells. Left, assay schematic. Right, ICAM-1 titration; points are mean ± s.d. of 3 independent transfections. **D.** A flow cytometry validation of constitutive activity in select integrin mutants within the full-length heterodimer, reported as the percentage of m24 (active conformation) to TS2/4 (total expression) positive cells; mean ± s.d., n = 3 replicates. Allosteric mutants that increase affinity lead to higher basal integrin activation. **E.** The average effects of all mutations (scale as in A) mapped to the structure of the αL I domain in complex with ICAM-1 (PDB 1MQ8; ICAM-1 shown as a white ribbon). **F.** The residues at the αL: ICAM-1 interface (top view, rotated 90° from E) are largely intolerant to mutation while maintaining ligand affinity, indicative of a surface optimized for a high-affinity interaction. **G.** Bulky hydrophobic residues buried in the core allosteric switch region (F265, F292, L302 and neighbors, shown as sticks colored by mean mutational effect) are optimized to maintain a low-affinity state. **H.** Residues peripheral to the switch core region (rotated 180° from G) are integral to allosteric activation.

We first analyzed mutational effects at residues in the direct protein-protein interface between αL and ICAM-1 in the published crystal structure (Fig. 2E)^28^. We expected that the conservation of this interaction, together with the primarily hydrophobic interactions that mediate its specificity, would yield an entrenched interface largely intolerant of mutation. Consistent with this expectation, most mutations in residues involved in direct protein contact markedly reduce integrin-ligand affinity, with very few mutational paths conferring increased affinity (Figs. 2A, 2F). Among the more tolerant interface residues, natural variation at M140 and H264 corresponds to neutral or affinity-increasing substitutions in our mutational data (Fig. S3I). Collectively, these data suggest selective pressures have sculpted an interface that is evolutionarily entrenched at a high-affinity optimum. Mutations in residues at the conserved metal-ion coordination site (MIDAS), which triggers a conformational change in the I domain upon completion of the coordination sphere by ligand binding ^29^ and is thus essential for integrin signaling, were also largely deleterious. In the hydrophobic ring surrounding the MIDAS, we found that even conservative substitutions at L204 and L205 are deleterious for ligand binding, consistent with the high sequence conservation of these residues within the αL clade (Fig. S3I).

In contrast to the direct ligand-binding interface, the C-terminus of the αL I domain unexpectedly contained a high concentration of neutral or even affinity-increasing mutations (Fig. 2A). This region contains the machinery that links ligand binding to integrin activation via a conformational allosteric relay mediated by adjacent bulky hydrophobic residues responding to MIDAS coordination^30^. Because substitutions at these bulky residues almost universally increased affinity (Fig. 2G), we hypothesized that the wild-type residues at these positions permit optimal switching between "open" and "closed" states of the I domain rather than maximizing affinity. Indeed, we found that introducing the representative affinity-enhancing mutation F265S at this allosteric relay site in the full-length αL receptor in human cells produced a more active basal integrin state that is likely detrimental for dynamic immune modulation (Fig. 2D). Because our TiteSeq analysis was performed in an open-stabilized background, it reports the affinity effect of these substitutions but decouples it from the penalty they impose on the full-length receptor for inappropriate switching permissiveness. This explains why these mutations score as gain-of-affinity in our DMS assay yet drive deleterious constitutive activation in cells.

We also identified sites beyond these known allosteric relay sites that follow a similar mutational trajectory (Fig. 2H), revealing a larger interaction network that governs the conformational positioning of the I domain’s C-terminus. Some of these sites, such as Q266 and A242, lie immediately adjacent to MIDAS and protein-protein interface residues, providing physical links between ligand binding and allosteric activation. These allosteric sites show a comparable evolutionary conservation to the protein-protein interface (Fig. S3J), suggesting that evolutionary constraints extend beyond ligand recognition to a network of residues spanning nearly half of the I domain. This network must maintain a low-affinity resting state while remaining poised to transmit allosteric conformational changes associated with ligand binding. Collectively, our DMS analysis of the αL I domain reveals a mutationally fragile, narrow landscape shaped by two opposing pressures: maintaining high ligand-binding affinity at the direct interface while preserving the low-affinity state at the C-terminus to ensure optimal allosteric switching.

### The promiscuous integrin αM I domain retains an optimized ligand-binding interface

We next used TiteSeq to investigate the mutational constraints shaping the I domain of the rapidly evolving, promiscuous integrin αM. αMβ2 is a highly pleiotropic immune receptor that acts either as an immune activator or suppressor across pathogen recognition, leukocyte migration, inflammation, and phagocytosis, depending on context. Consistent with these functions, it binds a broad, diverse array of ligands encoded by the host or by pathogen antagonists (Fig. S4A)^11,14^. We began with a host ligand: the complement opsonin iC3b, the first αM ligand to be described^31^. iC3b engages αM through its thioester-containing domain (TED), also known as C3d (Fig. S1B), which binds a region of the αM I domain analogous to where ICAM-1 engages αL and activates the domain through the MIDAS^32^. We reasoned that comparing αM binding to recombinant C3d and αL binding to ICAM-1 would reveal both shared principles and divergent binding landscapes between the specific (αL) and promiscuous (αM) integrin classes. Like αL, we generated a complete site-saturating library of the αM I domain, stabilized in the open conformation using previously characterized disulfide bonds, and validated expression in isogenic control yeast (Fig. S4B-D). The library recovered 100% of all possible missense substitutions (Fig. S4B). We performed TiteSeq on the αM I domain with C3d, generating a comprehensive genotype-phenotype map of their interaction with a 0.953 correlation between biological replicates (Fig. 3A-B, Fig. S4E-F). We validated the effects of representative αM I domain mutations from the yeast assay using full-length αM integrin in mammalian cells (Fig. 3C-D).

**Figure 3.**
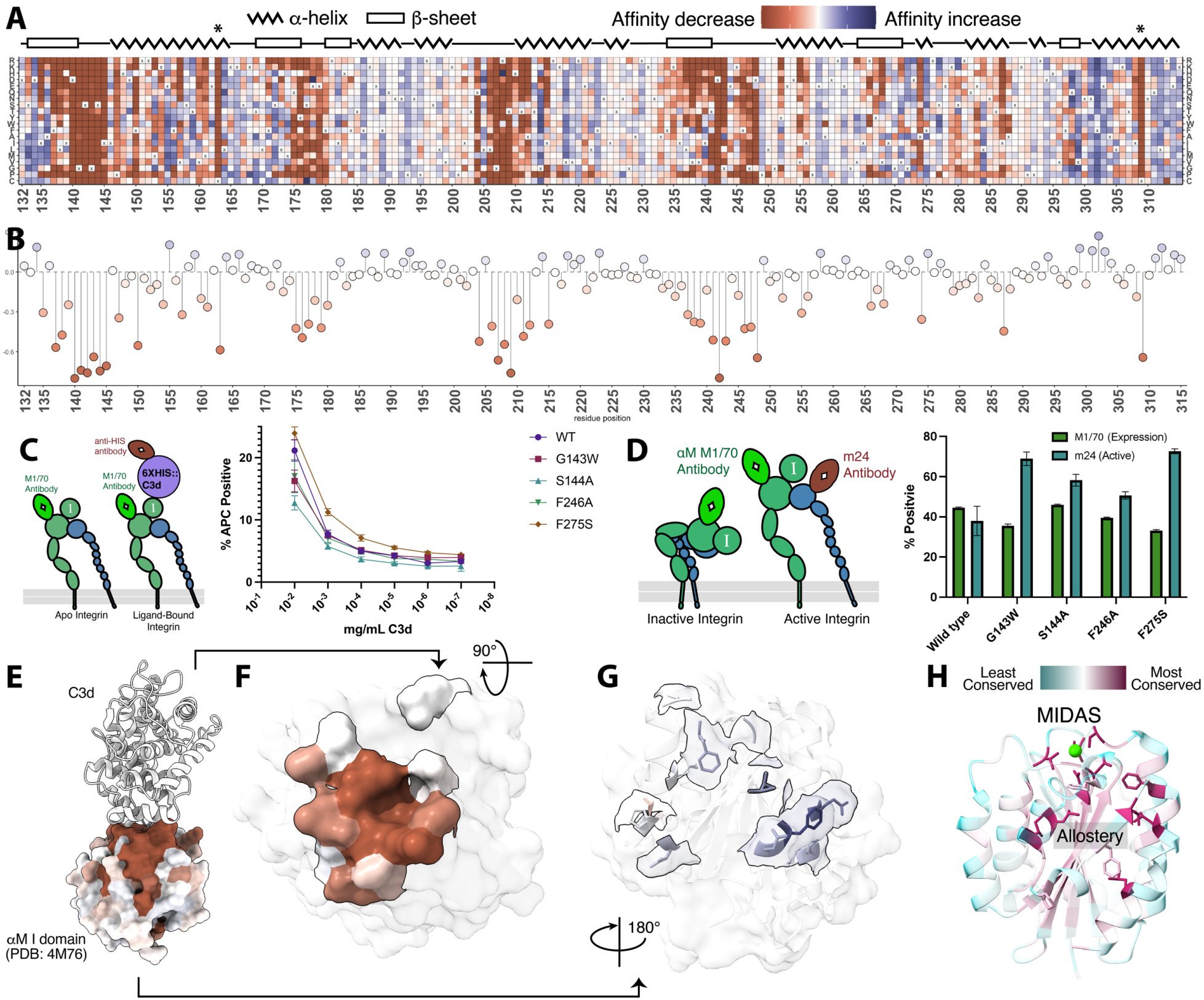
The promiscuous αM I domain optimizes native ligand affinity. **A.** A heatmap of the normalized effect of all single nonsynonymous mutations in the αM I domain on binding affinity to C3d. Wildtype residues are indicated with an “x”; red indicates a decrease in affinity and blue an increase in affinity, on a scale normalized as in Fig. 2A. Secondary structure is shown above; asterisks mark the engineered Q163C/Q309C disulfide positions. Data are from library 2; the replicate library is shown in Fig. S4F. **B.** A lollipop plot of the average mutational effect on binding affinity to C3d at each position. **C.** Flow cytometry validation of the effects on ligand binding in select mutants within the context of the full integrin heterodimer. Expression was detected with M1/70 (αM); bound C3d was detected with an anti-His antibody. Points are mean ± s.d., with 3 replicates. **D.** A flow cytometry validation of constitutive activity in select αM I domain integrin mutants within the full-length heterodimer, reported as the m24:M1/70 percentage; mean ± s.d., n = 3 replicates. The β2 D54A background was used to prevent trans-homodimer competition. **E.** The average effects of all mutations mapped to the structure of the αM I domain in complex with C3d (PDB 4M76; C3d shown as a white ribbon). **F.** Like αL: ICAM-1, the αM: C3d interface (top view, rotated 90° from E) is largely mutationally constrained. **G.** Like αL: ICAM-1, mutations in residues within the allosteric switch region involved in signaling are strongly gain-of-affinity (rotated 180° from F). **H.** The conservation of residues in the I domain across vertebrate leukocyte α integrin genes (from the alignment in Fig. S4I) mapped to the structure of the closed αM I domain (PDB: 1NA5). Residues are most conserved in the MIDAS, hydrophobic core, and allosteric switch, while peripheral mutable residues are less conserved and contribute to specificity. The MIDAS metal ion is shown as a green sphere.

As with αL, several features of the data validate our approach. Residues necessary for the stabilizing disulfide were intolerant to mutation, confirming C3d’s preference for the open, active conformation. Buried secondary-structure residues showed the greatest mutational constraint and were largely intolerant to substitution, consistent with mutations at these residues impairing protein expression and with AlphaMissense predictions (Fig. S4G). Intriguingly, even in otherwise constrained regions, αL-like substitutions in the αM I domain, such as I139F and V239A, are relatively well tolerated (Fig. S4H). This suggests that sequence context, rather than position alone, determines tolerance at these sites. This also helps explain why buried structural residues are not strictly conserved across all I domains (Fig. S4I) despite the high cost we observed for most single missense substitutions.

We hypothesized that rapid evolution and ligand promiscuity might leave αM with a less optimized protein-protein interface than αL. To test this, we mapped mutational effects onto the contact surface defined by the published αM/C3d co-crystal structure^33^ (Figs. 3E-F). Contrary to this expectation, the αM/C3d interface proved as mutationally intolerant as αL/ICAM-1: only 5/304 interface substitutions increased affinity at least 2 standard deviations above the mean, compared with 11/380 for αL, and most substitutions reduced binding (Figs. 3A, 3E-F). The αM interface therefore also sits at a local affinity optimum, consistent with the similar affinities reported for the two interactions^34,35^. These data rule out the simplest explanation for αM’s promiscuity: that a degraded endogenous interface accommodates many partners at the cost of optimizing any one of them.

Our analyses further reveal that the αL and αM I domains also share their allosteric organization. Like with αL, the αM allosteric switch region contains bulky aromatic residues occupying a low-affinity minimum that preserves a functional allosteric relay (Fig. 3G). These switch regions are among the most conserved surfaces of vertebrate I domains, with several residues shared between αL and αM (Fig. 3H). Thus, binding to host ligands follows the same organizing principle in both the specific and the promiscuous receptor: a high-affinity interface coupled to a low-affinity allosteric switch (Fig. S4J), consistent with prior structural studies on integrin activation^8,28,30^. Promiscuity in αM must therefore arise from something other than the architecture of its canonical interface.

### A shared charged core and peripheral tradeoffs underlie αM promiscuity

Thus far, both our DMS analyses involved integrin binding to endogenous host ligands. We speculated that the rules might differ for αM binding to pathogen-encoded antagonistic ligands, creating an arms-race-like dynamic in which pathogenic ligands evolve to increase binding affinity and integrins evolve to evade binding. Moreover, αM variants that increase affinity for one ligand might decrease it for another^36^. To investigate this possibility, we performed TiteSeq on the αM I domain with Leukocidin GH (LGH), a pore-forming toxin from *S. aureus* (Fig. 4A, S5A-B). αMβ2 serves as the surface receptor that recruits the LGH pore complex to the membrane, driving lytic rupture^37^ (Fig. S5C). Previous studies have shown that species-specific differences in the αM I domain can alter LGH binding ^19^. DMS analyses could comprehensively map the mutational paths by which αM might escape this virulence factor while preserving its endogenous interactions.

**Figure 4.**
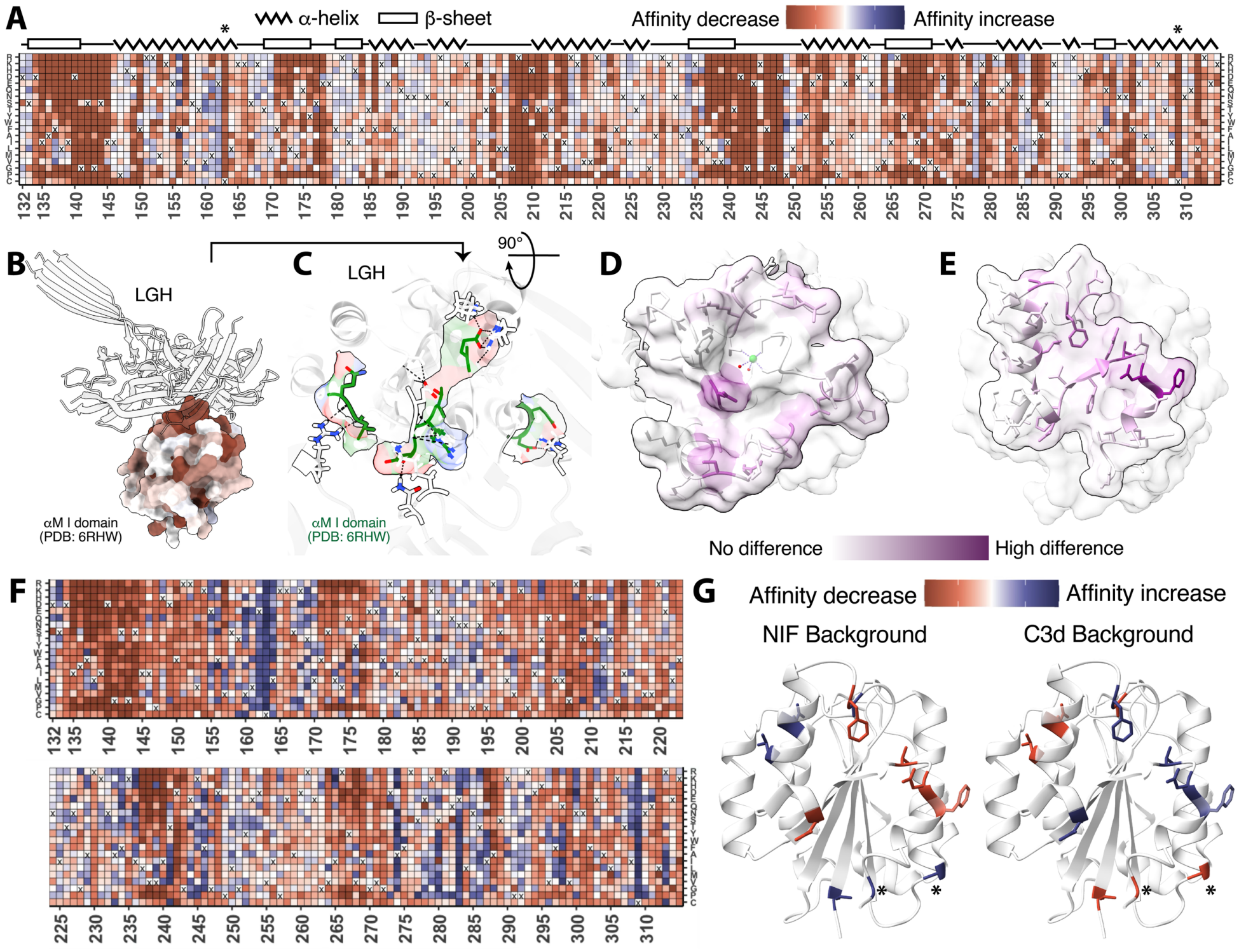
Mutational tradeoffs pervade the αM I domain. **A.** A heatmap of the normalized effect of all single nonsynonymous mutations in the αM I domain on binding affinity to LGH. Annotation, scale, and asterisks are as in Fig. 3A. **B.** The average effects of all mutations mapped to the structure of the αM I domain in complex with LGH (PDB 6RHW; LGH shown as a white ribbon). **C.** Charged interactions contribute exceptionally to the αM: LGH interface, with a high representation of hydrogen bonds and salt bridges (hydrogen bonds and salt bridges by PISA, shown as dashed lines; αM side chains in green, LGH in white). **D-E.** The structural mapping comparing the relative effects of each mutation between the C3d and LGH mutational backgrounds, colored by the absolute per-residue difference in normalized binding score (C3d minus LGH); darker purple indicates a larger difference, irrespective of sign. Differences are notable in charged peripheral residues at the interface (D) and some allosteric control switch residues (E). **F.** A heatmap of the normalized effect of all single nonsynonymous mutations in the αM I domain on binding affinity to NIF, split across two rows. Annotation and scale as in A. **G.** The average mutational effect on allosteric switch residues in the αM I domain is highly opposed in either the NIF (left) or C3d (right) DMS backgrounds. Asterisks mark the engineered disulfide positions.

We found that an open conformation is favored for αM/LGH interaction; disrupting the disulfide bond that stabilizes the open conformation abolished interactions (Fig. 4B). The αM/LGH interface is nonetheless chemically distinct from the hydrophobic αL/ICAM-1 interface: the co-crystal structure^38^ shows it is dominated by charge-based interactions. As a result, charge losses and reversals are strongly detrimental across the αM/LGH network (Fig. 4C). Strikingly, five of these charged residues are equally required for αM/C3d binding, and mutational effects in these residues are frequently similar between the two ligands (Fig. S5D), defining a shared charged core in the αM domain on which both ligands (one host and one pathogen) depend. This shared dependence is consistent with extreme surface charge as a general contributor to αM’s promiscuity^39^. Beyond the direct interface, shared loss-of-affinity variants in secondary-structure regions reflect mutations that disrupt protein stability for both ligands. The conserved MIDAS core, essential for both ligand binding and activation, can be flanked either by hydrophobic residues that enforce specificity (as in αL) or by charged, substitution-tolerant residues that accommodate multiple ligands (as in αM).

Despite this shared core, however, the two ligands diverge sharply in mutational tolerance at the periphery of the ligand-binding interface. To highlight differences in the mutational landscapes of αM I-domain binding to C3d versus LGH, we calculated a difference map between the C3d and LGH landscapes, emphasizing residues whose effects reverse between ligands (gain-of-affinity for one, loss for the other; Fig. S5E). We find that mutations with ligand-binding tradeoffs are concentrated in the peripheral, ligand-specific regions of the top I-domain interface (Fig. 4D), defining discrete separation-of-function regions. These reversal sites overlap the rapidly evolving residues we identified in primates and reported previously^19^ (Fig. S5F). However, the allosteric switch behaves differently for the two ligands: substitutions at allosteric-relay residues uniformly increase affinity for C3d, whereas the same substitutions have variable or neutral effects on LGH (Fig. 4E). This asymmetry is consistent with C3d acting predominantly through the high-affinity conformation, whereas LGH initially engages the open αM I domain and is delivered to the membrane before αMβ2 relaxes toward a low-affinity state and releases LGH^38^ (Fig. S5C). Alternatively, this asymmetry could reflect direct LGH contact with this region. Together, these data show that αM partitions its binding surface into a shared core that all ligands require, and peripheral contact and allosteric surfaces where ligand-specific tradeoffs concentrate.

### The hookworm immunosuppressor NIF engages the closed αM I domain

The tradeoff in affinity landscapes between host and pathogen ligand binding to the αM I domain raised the possibility that some pathogen-encoded ligands might subvert the conformational switch altogether. To explore this possibility, we investigated the hookworm protein Neutrophil Inhibitory Factor (NIF), which suppresses host immunity by binding to the αM I domain to evade detection^40–42^ (Fig. S6A). Like many I-domain ligands, including those described in this study, this interaction depends on the MIDAS. Unlike many other I-domain ligands, however, previous work suggests this interaction is independent of I-domain conformation, as NIF binds equally well under both I-domain-activating (Mn^2+^) cation conditions, or ‘open’ conformations, and non-activating (Ca^2+^) cation conditions, or ‘closed’ conformations ^41^. This suggests that NIF uses biochemically distinct mechanisms to co-opt the essential MIDAS machinery from other characterized host or pathogen ligands.

To understand how NIF binds to the αM I domain, we performed TiteSeq on the αM I domain binding to NIF (Fig. 4F, Fig. S6B-C). As with previous datasets, we found that buried secondary structure is largely mutationally intolerant. However, disrupting the stabilizing disulfide bridge, or the bulky aromatic residues involved in allosteric relay, had the opposite effects on αM I domain binding to NIF versus C3d or LGH (Fig. 4G). This suggests that, unlike C3d or LGH, NIF may prefer binding the closed I domain conformation, despite depending on the essential MIDAS cation that normally stabilizes the open conformation upon ligand binding. This conflicts with the prevailing model in which I domain ligands preferentially bind and stabilize open, active conformations^43^, and goes beyond the reported conformational indifference of NIF^41^. We therefore turned to structural analysis to test NIF’s conformational preference directly.

### NIF co-opts the αM ion coordination site to prevent activation

Integrin ectodomain heterodimers occupy a spectrum of structural states, ranging from a compact, closed conformation associated with low ligand affinity to an open conformation associated with high ligand affinity (Fig. S1A). These ectodomain states are directly coupled to I-domain conformation and, ultimately, activation of signaling. To understand how NIF might favor binding to a closed conformation of the αM I domain, we performed single-particle electron microscopy analyses of the αMβ2 ectodomain/NIF complex in buffers with varying cation conditions. We found that NIF is distinct from all I-domain integrin ligands analyzed so far: our negative stain 2D class averages show NIF bound to integrin ectodomains in all conformations (Fig. S7A). To further characterize the αMβ2/NIF interaction, we used cryoEM in Mn^2+^-containing buffer conditions that favor the active integrin conformation. We determined a 3.5Å resolution map showing integrin in the open conformation with clear density for the I domain and NIF (Fig. 5A, Fig. S7B-C). However, this map was anisotropic in resolution and lacked high-resolution features of the NIF epitope, likely due to the I domain’s extensive flexibility relative to the rest of the ectodomain, as is seen in other studies of integrin-ligand interactions^44^.

**Figure 5.**
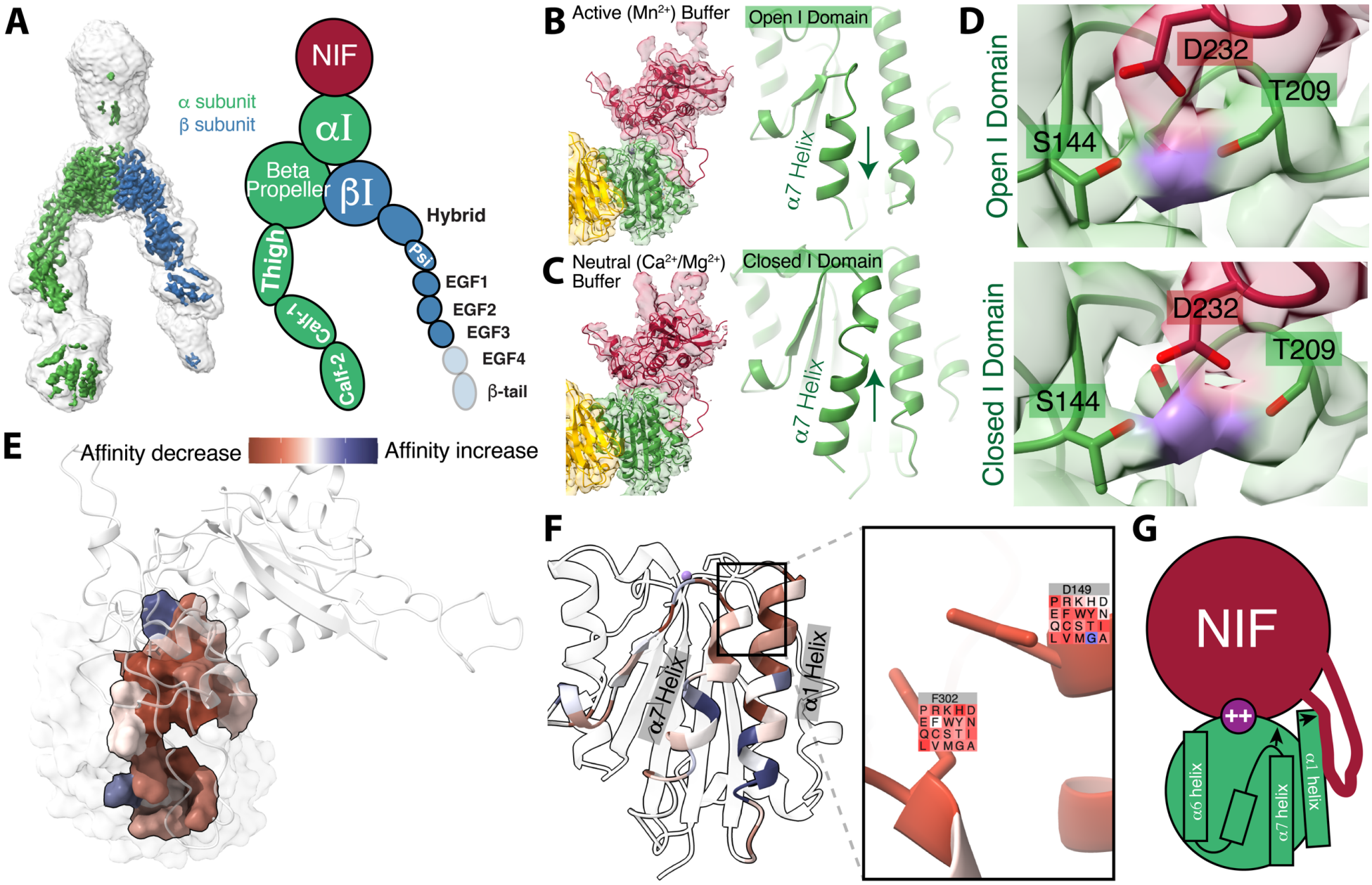
NIF closes the αM I domain. **A.** The cryoEM structure of αMβ2 ectodomain bound to NIF (3.5 Å) shows that NIF interacts at the canonical ligand-binding region on the αM I domain. Left, map colored by subunit (α, green; β, blue at high threshold; gray indicates the low threshold, unsharpened map). Right, domain schematic of the αMβ2: NIF complex. **B-C.** Structural models of NIF bound to the I domain in either activating (Mn²⁺) (B) or physiological (Ca²⁺/Mg²⁺) (C) buffers show that NIF engages the I domain in the open conformation under activating conditions and in the closed conformation under physiological conditions. Right panels show the position of the α7 helix in each state; arrows indicate the direction of its displacement. NIF, red; αM I domain, green; LM2/1 Fab, yellow. **D.** CryoEM data shows NIF coordinates the αM MIDAS in both open (top) and closed (bottom) conformations, via NIF D232; αM S144 and T209 complete the coordination sphere. The MIDAS ion (Mn²⁺ in the open state, Mg²⁺ in the closed state) is shown as a purple sphere. **E.** The average mutational effect per residue (scale as in Fig. 3A), mapped to the αMβ2:NIF structure, indicates that the extra NIF loop cascades down the side of the αM I domain, wedged between the α1 and α3 helices (labeled), and is a critical determinant of ligand binding. **F.** The D149G mutation increases NIF affinity by creating more space for F302 to occupy the closed conformation without affecting hydrophobic interactions. Inset: per-substitution normalized binding scores at D149 and F302, colored as in Fig. 3A. **G.** A model for NIF’s immune evasion. The extension loop inactivates the I domain via interactions with the α1 and α3 helices, favoring the α7 helix to occupy a closed state (see Fig. S1A for details on integrin activation).

To overcome this hurdle, we bound the complex to the I-domain antibody LM2/1 to facilitate alignment in the binding region (Fig. S7D-G). Furthermore, we conducted this experiment in a Mg^2+^- and Ca^2+^-containing, more physiological buffer that permits both open and closed I-domain states (Fig. 5B-C). Comparing these two structures, we found that NIF contains an ion-coordinating acidic residue that occupies a virtually identical position in both structures and conditions (Fig. 5D). Unexpectedly, the NIF-bound I-domain clearly occupies a closed conformation in the more physiological buffer conditions (Fig. 5C). NIF therefore coordinates the MIDAS ion in both the open and the closed state, violating the accepted paradigm in which MIDAS coordination by a bound ligand drives I-domain opening and downstream integrin activation. This structural result confirms the conformational preference inferred from our DMS analyses (Fig. 4F).

To understand how NIF achieves this exceptional binding to the closed I-domain conformation, we compared its binding to other ligands that bind the αM I domain in the open conformation. We found that NIF binds to the top region of the I domain and shares many overlapping contact residues with other structurally characterized ligands, such as LGH and C3d. Consistent with this, NIF depends on the same charged core that C3d and LGH require; many of the mutations deleterious for LGH and C3d binding are also deleterious for NIF binding (Fig. 5E, Fig. S6D-E). This extends the shared-core principle above to a third, structurally unrelated ligand. However, exceptions exist: residues largely neutral for C3d binding, such as R151 and K200, are deleterious for NIF binding (Fig. S6D).

Unlike C3d, LGH, and all other structurally characterized I domain ligands so far, NIF contains an unstructured loop that runs down the side of the I domain, wedging tightly between its α1 and α3 helices (Fig. 5E). Although conformational shifts occur most dramatically in the α7 helix to drive I domain opening, this movement depends on reciprocal interactions between α7 and α1, which ultimately pull α1 away from α3^45^. NIF’s loop holds α1 and α3 together, opposing the movement required for opening (Fig. 5C). This model predicts that widening the pocket that accommodates αM F302 of the closed α7 helix would increase NIF affinity, which we see in the αM D149G substitution (Fig. 5F). Differing mutational constraints at the α1 helix between NIF and C3d further support this model (Figs. 3A, 4F).

Together, our cryoEM structures and DMS analyses show that NIF is an exceptional ion-coordinating, activation-blocking ligand that engages the canonical MIDAS while stabilizing the inactive I domain conformation. By occupying the shared ligand-binding surface without triggering activation, NIF is well positioned to antagonize αMβ2 signaling during hookworm infection (Fig. 5G).

### Dual engagement of iC3b enables αMβ2 to discriminate a self-ligand from pathogen mimics

Our studies of the pathogenic NIF and LGH antagonists suggest that the odds are stacked against the αMβ2 I domain, whose escape pathways are limited by αMβ2’s need to bind endogenous ligands and by the demands of ligand promiscuity. How, then, can this receptor stay competitive under such pathogen pressure, especially given the lack of pathways to increased affinity for host ligands at the common interaction surface? Host proteins that face such competition with pathogenic mimics at common interaction interfaces often expand their interaction interfaces to gain discrimination between self and non-self ^46,47^. We speculated this might also be the case for the αMβ2 integrin. Consistent with this hypothesis, prior work implicated non-I regions as essential for αMβ2 function^48–50^, and our analyses identified sites outside of the I domain undergoing positive selection (Fig. 1D). Previous studies specifically suggested that the complement opsonin iC3b, an essential ligand for αMβ2-mediated phagocytosis of pathogenic invaders, binds outside of the I domain and dramatically increases its affinity for αMβ2 ^51,52^. In contrast, C3d alone, which is a fragment of the larger iC3b, binds only the I-domain ^53^. Where iC3b engages αMβ2 beyond the I domain, and how that engagement enhances affinity, remains unknown (Fig. S9A).

To address this gap, we turned to cryoEM analysis of the αMβ2/iC3b complex. As in prior studies^32,34^, our efforts were hindered by αMβ2’s strong preference to dimerize (a homodimer of two αMβ2 heterodimers) under activating ion conditions, thus preventing iC3b binding (Fig. S8A). To circumvent this hurdle, we first attempted to identify dimer-breaking mutations by determining a structure of the αMβ2 homodimer; however, a strong preferred orientation on the EM grid precluded a structure at a resolution where individual residues could be identified (Fig. S8B). We found that adding LM2/1 broadened the range of particle orientations, yielding a more isotropic map with sufficient information to generate an αMβ2 homodimer model (Fig. S8C-F). This structure shows the hybrid and PSI domains of the opposing β2 subunit (β2’) occupying the canonical ligand binding region at the top of the αM I domain, with β2’ D54 coordinating the MIDAS (Fig. S8G). It is unclear whether this homodimer interaction reflects a physiologically relevant autoinhibitory or clustering mechanism of αMβ2. Nevertheless, when we mutated this residue (β2 D54A) the αMβ2 homodimer no longer formed, which allowed us to use this mutant to structurally characterize αMβ2’s interaction with iC3b (Fig. S8H). We anticipate this mutation will enable future biochemical and structural studies of interactions this critical integrin makes with a variety of ligands.

We determined the αMβ2/iC3b structure to 3.6Å (Figs. 6A, S9B-C). As with NIF, the initial limited resolution could be improved by the addition of an antibody fragment to aid in the alignment of the ligand-binding region (Fig. 6C, Fig. S9D-E), allowing us to create a composite model from high-resolution data for nearly the entirety of iC3b (Fig. 6B). Surprisingly, we found that C3d (which is also referred to as the “TED” domain when still attached to the C3c region in iC3b) is the only region of iC3b that binds to the αM I domain. Our map revealed the remainder of the iC3b protein (the “C3c” region) packs against the αM β-propeller region. This structure shows why only certain cleavage intermediates of the opsonin can bind the αMβ2. Uncleaved C3b rigidly confines the TED/C3d domain to the rest of the molecule, precluding αMβ2 interaction. However, upon proteolytic cleavage, C3b converts to iC3b, which is comprised of the TED/C3d domain attached to the C3c region by a flexible linker. This allows dual engagement of iC3b to αMβ2: TED/C3d region binding to the I domain, and the C3c region binding to the β propeller region, as revealed by our αMβ2/iC3b structure (Fig. 6D). Further cleavage releases the C3c region, permitting the preserved TED/C3d interaction with the I domain with or without C3c.

**Figure 6.**
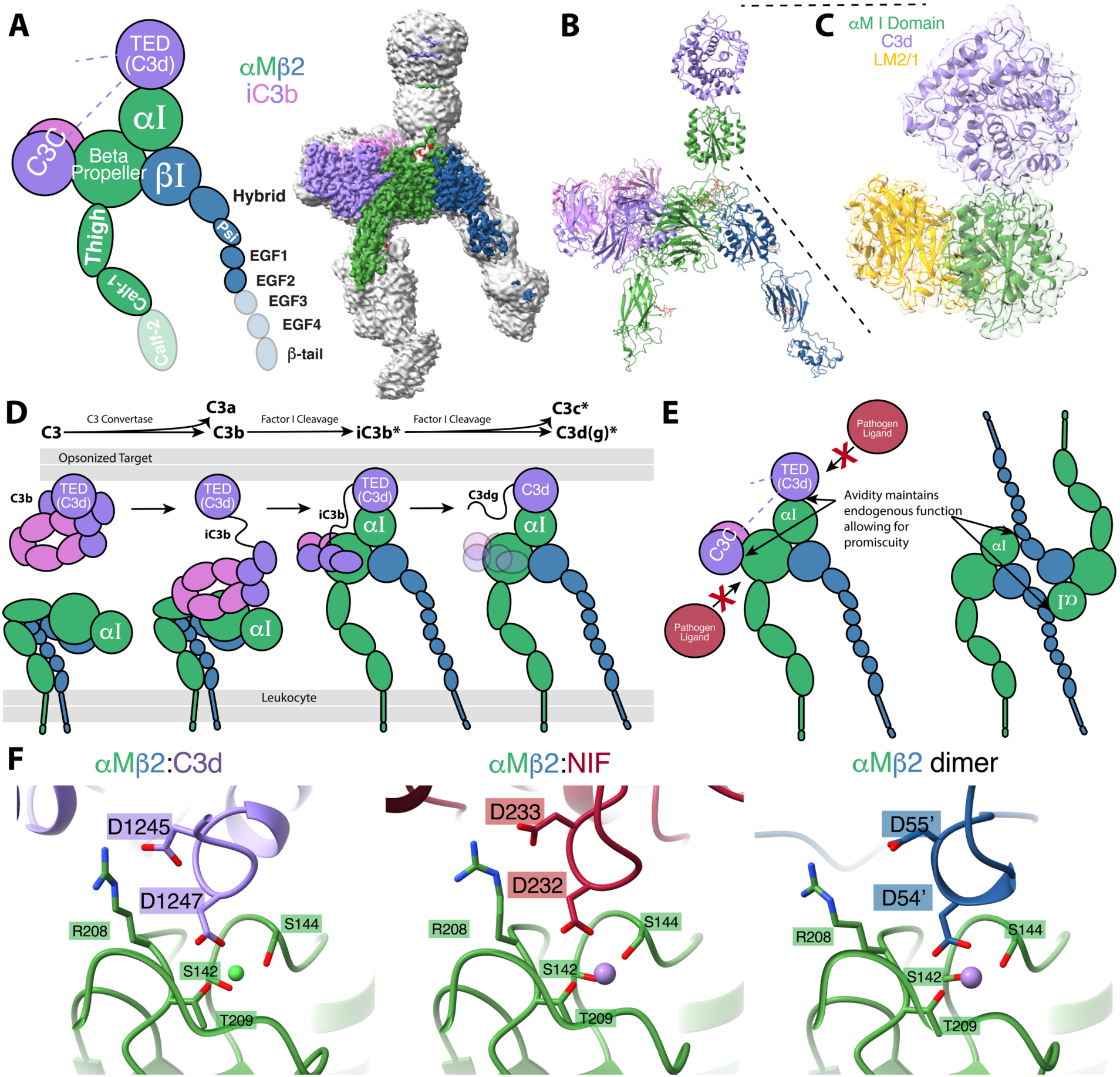
Avidity generates novelty in ligand binding by αMβ2. **A.** The cryoEM structure of the αMβ2 D54A mutant bound to iC3b (3.6 Å). The C3c region of iC3b wraps tightly around the beta-propeller region of αM. Left, domain schematic; right, cryoEM map colored by subunit (αM, green; β2, blue; iC3b, purple; unassigned density, white). **B.** The composite molecular model of αMβ2: iC3b in the open, active conformation. Coloring as in A. **C.** The focused cryoEM structure of the αM I domain bound to C3d and LM2/1 antibody (3.3 Å), from which the iC3b composite model in B was built. **D.** (Top) A schematic of the opsonization complement cascade^85^. Asterisks indicate fragments capable of binding αMβ2. (Below) A molecular model by which avidity allows for stepwise binding and activation of αMβ2 to opsonized targets. The C3c region provides a high-affinity surface to bring αMβ2 close to the target, allowing for subsequent MIDAS-based activation by the TED/C3d region. This activation can be maintained following cleavage into C3dg. **E.** A model for how endogenous ligands may outcompete pathogenic modulators through avidity, shown for the iC3b-bound receptor (left) and the αMβ2 homodimer (right). Red crosses indicate pathogen ligands excluded by dual occupancy of iC3b. **F.** A shared molecular language for ligand binding by the promiscuous αM I domain: each partner donates a single acidic side chain to the MIDAS at a near-identical position — C3d D1247, NIF D232, and β2′ D54 of the opposing heterodimer in the αMβ2 homodimer. αM S142, S144, T209 and R208 are shown for reference; MIDAS ions are green (Mg²⁺) or purple (Mn²⁺).

A promiscuous binding surface is inherently vulnerable to mimicry, so a receptor can only afford promiscuity at the I domain if it retains a separate means of identifying its essential host ligands. By engaging both the I domain and the β-propeller, iC3b gains an avidity-based advantage (the combined affinity of two simultaneous contacts within one receptor-ligand pair) that pathogenic ligands restricted to the I domain cannot match (Fig. 6E). Consistent with our model, we find that iC3b’s position also sterically competes with the *Bordetella* adenylate cyclase toxin^44^, which binds to the side of αMβ2 yet cannot extend to the I domain (Fig. S9F). Our avidity-based model is further consistent with prior studies implicating multiple points of contact between αMβ2 and fibrinogen, another well-characterized host ligand^54^.

Together, our results identify two components that enable promiscuity while resisting mimicry. At the I domain, a charged, substitution-tolerant core allows structurally unrelated ligands to engage a single surface; indeed, our structures, together with previous work, reveal a shared structural motif among highly dissimilar ligands (Fig. 6F), suggesting that convergence on a common binding element may provide a means of receptor promiscuity. Peripheral separation-of-function regions then permit ligand-specific tuning of affinity. However, such a strategy is susceptible to pathogen mimicry. Expanding its interactions beyond the I domain to increase avidity allows αMβ2 to distinguish essential host ligands from pathogen mimics that have converged on that same surface. Promiscuity at the canonical interface is therefore possible only because discrimination is recovered elsewhere.

## Discussion

Promiscuity in a binding domain could arise in several ways: by degrading a shared interface until it tolerates many partners, by conformational plasticity that remodels one interface for each ligand, or by recruiting surfaces beyond the canonical site. Our results discriminate among these possibilities by directly comparing affinity landscapes for two I domain-containing integrins: a highly specific αL integrin binding its cognate ligand to a promiscuous αM integrin binding one host and two pathogen ligands. Our findings rule out the first possibility: despite its promiscuity and rapid evolution, the αM I domain interface is as mutationally intolerant, and as close to a local affinity optimum, as that of the highly specific αL. Instead, we find that αM accommodates structurally unrelated ligands at a charged, substitution-tolerant core, with peripheral separation-of-function regions that permit ligand-specific tuning. We also show that pathogens can exploit promiscuous integrin receptors using conformational plasticity. Although ligand binding canonically leads to open integrin conformations and receptor activation, we find that the hookworm immunosuppressive NIF coordinates the MIDAS ion while holding the I domain closed. Finally, we show that expanding interactions and avidity beyond the I domain allow promiscuous integrin receptors to still successfully distinguish an essential host ligand from pathogen mimics that have converged on the same promiscuous surface. Specificity is therefore not relaxed in promiscuous integrins but instead expanded beyond the canonical interface.

Our results paint a highly dynamic picture of a single ligand-binding domain facing differing pressures to entrench or innovate based on evolutionary and functional constraints. In αMβ2, ligand-binding conflicts extend beyond the canonical interface, which cannot escape pathogen antagonists without also losing binding to host ligands. This contrasts sharply with the closely related αLβ2, whose ligand-binding domain shows mutational trends consistent with an optimized interface under no diversifying pressure. These architectures may explain the evolutionary patterns we observe. Entrenched specific receptors such as αE and αL integrins are retained as stable orthologs, whereas promiscuous receptors like αM/D/X, whose discrimination rests partly on surfaces beyond the ligand-binding interface, both diversify that interface and turn over by recurrent duplication and loss. Given that these divergent strategies have recurrently arisen across vertebrate evolution, we expect it is beneficial for species to express both styles of receptor, specific and promiscuous, despite the cost of pathogenic co-option. Understanding the ligand-binding profiles of ancestral intermediates may shed further light on how these two divergent strategies arose^55^.

The structures reported here resolve ligand-bound αMβ2 complexes that have eluded the field for over two decades, in part because the receptor’s strong preference to homodimerize has frustrated structural characterization; the β2 D54A substitution we identify removes this barrier and should enable further structures of this heavily studied receptor. Our structures and DMS analyses also suggest how unrelated proteins can bind the I domain of the promiscuous αM integrin. Together with previous work, they reveal a shared structural motif among ligands as dissimilar as a complement fragment, a bacterial pore-forming toxin, and a hookworm immunosuppressor (Fig. 6F). Convergence on a common binding element may therefore be a general route to receptor promiscuity and raises the possibility that additional αM ligands could be recognized from this motif alone. Our αMβ2 homodimer structure offers a further example: β2’ D54 engages the MIDAS at the same position NIF uses, suggesting that the canonical site is accessible to a wider range of partners than its ligands alone.

The genotype-phenotype datasets we generate also reveal separation-of-function regions for targeted integrin therapeutics, which have historically failed because broadly inhibiting or activating pleiotropic receptors causes off-target effects^56,57^. Because substitutions in these peripheral regions raise affinity for one ligand while lowering it for another, they define surfaces where a modulator might block αMβ2 engagement of a pathogen ligand without compromising complement-mediated phagocytosis, or the reverse. The allosteric relay offers a complementary target: residues there sit below their affinity optimum, and our data show what is gained and lost by altering them. Combined with phylogenetic analyses, our maps also provide the tools to comprehensively compare epistatic effects of mutations in orthologous domains that open evolutionary pathways for seemingly constrained residues.

The structural and mutational data presented here provide crucial snapshots of these complex receptor-ligand interactions, but they are snapshots. We introduced stabilizing mutations to generate high-resolution genotype-phenotype maps of αLβ2 and αMβ2’s ligand-binding landscapes, yet our data suggest the I domain’s ability to fluctuate dynamically between open and closed states is critical for the immune balance these receptors must strike. Indeed, introducing high- or low-affinity conformations dramatically disrupts this balance *in vivo* ^58,59^. Likewise, in our structural data, we varied buffer conditions to favor certain stabilized integrin-ligand conformations, and the stepwise intermediates that likely occur pervasively in vivo are not reflected ^60^. Two further limits bound what our mutational data can say. We measured binding affinity on the yeast surface rather than receptor function, and although representative substitutions behaved comparably in full-length receptors in mammalian cells, the landscapes themselves report affinity alone. Finally, our DMS analyses for affinity covered only the I domain, leaving unmapped the β-propeller surface that our iC3b structure shows is central to discrimination of at least some ligands. Future work probing these structural interactions in their native contexts using tomographic, force measurement, and high-resolution fluorescence approaches will shape our understanding of the dynamics that tip the molecular balance towards closed, inactive or open, active states.

## Materials and methods

### DNA constructs for mammalian and bacterial expression

The regions encoding the wildtype αM ectodomain (M1-N1105, used for integrin:NIF complex) followed by a C-terminal linker (GTGG), HRV 3C cut site (LEVLFQGP), acidic coil motif (AQCEKELQALEKENAQLEWELQALEKELAQ) and Strep-Tag II (WSHPQFEK*) or the β2 ectodomain (M1-N700) followed by a C-terminal linker (DTSG), HRV 3C cut site (LEVLFQGP), basic coil motif (AQCKKKLQALKKKNAQLKWKLQALKKKLAQ) and 6xHIS tag inserted into a pcDNA3.1-Hygro(-)-like backbone were synthesized commercially (GenScript). Coding sequences for the full length αM, αL and β2 were generated by replacing the C-terminal ectodomain tags with G-blocks (IDT) encoding the respective transmembrane and C-terminal tail regions via standard cloning techniques. The αMβ2 ectodomain dimer mutation (β2 D54A) used for structural analyses as well as the full length integrin point mutations (αM G143W, S144A, F246A, F275S and αL L205W, F265S, H275D, F292S) used in mutational scanning validation were generated by site-directed mutagenesis. The ICAM-1 ectodomain was previously published^8^. A G-block (IDT) encoding the postprocessed *A. caninum* NIF ectodomain (N18-L274) was inserted into a pcDNA3.1-Hygro(-)-like backbone with an N-terminal CD33 signal sequence (GMPLLLLLPLLWAGALA) and C-terminal linker (DTSG), HRV 3C cut site (LEVLFQGP) and 6xHIS tag using standard cloning techniques. The human C3 complement fragment C3d (G991-D1288) was synthesized as a bacterial codon-optimized G-block (IDT) and inserted into a modified pET vector with a C-terminal 6xHIS tag. Codon-optimized G-blocks encoding *S. aureus* leukocidin G with C-terminal 6xHIS tag and leukocidin H were inserted into a pETDUET plasmid using standard cloning techniques.

### Protein expression and purification

Integrin αMβ2, NIF, and ICAM-1 ectodomains were expressed and purified as previously reported for αEβ7^8^. Briefly, protein expression was performed according to the “Max Titer’’ manufacturer recommendations in ExpiCHO cells (ThermoFisher). A ratio of 3:2 α:β integrin DNA was transfected for a total of 1µg of DNA per mL of cell culture. For NIF and ICAM-1 a total of 1µg of DNA per mL of cell culture was used for transfection. Cells were grown to a concentration of 7-10 x 10^6^ cells/mL at 37°C, 8% CO_2_, and 90% humidity then split to 6 x 10^6^ cells/mL and transfected according to manufacturer recommendations. Following this, cells were fed according to manufacturer recommendations and shifted to 32°C for subsequent growth. 7-8 days post-transfection, cell supernatant was harvested via low-speed and medium-speed centrifugation, then diluted 2:1 into HisTrap Binding Buffer (20mM NaPO_4_, 500mM NaCl, 20mM imidazole, pH 7.4). The clarified supernatant was flowed over a 5mL HisTrap FF Crude column (Cytiva) equilibrated in HisTrap Binding Buffer and eluted in HisTrap Elution Buffer (20mM NaPO_4_, 500mM NaCl, 500mM imidazole, pH 7.4). Integrins were concentrated and incubated overnight in 1:10 (w/w) of 3C protease at 4°C. The next day the cleaved protein was further purified via preparative gel filtration chromatography in integrin storage buffer (20mM Tris-HCl pH 7.4, 150mM NaCl, 1mM MgCl_2_, 1mM CaCl_2_), concentrated, snap frozen in 10% v/v glycerol and stored at −80°C. ICAM-1 and NIF were further purified via preparative gel filtration chromatography in TBS (20mM Tris-HCl pH 7.4, 150mM NaCl), concentrated, and stored immediately following HisTrap purification.

C3d was expressed and purified as previously described^33^ with slight modifications. Briefly, BL21 LOBSTR cells containing the expression plasmid were grown to an OD_600_ of 0.6, induced with 0.1mM IPTG, and incubated with shaking overnight at 18°C. The following day cells were harvested at 4000xg for 30 minutes at 4°C and resuspended in 10mL/L of cell culture in HisTrap binding buffer (20mM NaPO_4_, 500mM NaCl, 500mM imidazole, pH 7.4) with EDTA-free cOmplete protease inhibitor cocktail (Roche) and 1mM PMSF. The cells were lysed via sonication on ice for 3 minutes and the lysate was clarified for 30 minutes at 4°C, 30000xg. The lysate was flowed over a 5mL HisTrap FF Crude column (Cytiva) equilibrated in HisTrap binding buffer, washed with 5 CV of binding buffer, and eluted with HisTrap Elution Buffer. Peak fractions were concentrated and further purified via gel filtration chromatography on a Superdex 200 Increase 10/300 GL (Cytiva) in TBS (20mM Tris-HCl pH 7.4, 150mM NaCl), pooled, concentrated, and snap frozen in 10% v/v glycerol. LeukocidinGH was expressed and purified using the same protocol as C3d.

The LM2/1 antibody (eBioscience) and iC3b (CompTech) were purchased commercially and stored according to manufacturer instructions.

### nsEM sample preparation

Wildtype αMβ2 ectodomain as well as the D54A variant were diluted to a final concentration of between 2 and 20µg/mL in integrin active buffer (20mM Tris-HCl pH 7.4, 150mM NaCl, 1mM MnCl_2_). For NIF complexes, the wildtype αMβ2 ectodomain was incubated at a 2:3 molar ratio with NIF in integrin storage buffer for 30 minutes prior to grid application. 3µL of integrin was applied to a glow-discharged 400 mesh copper glider grid with a thin layer of formvar and carbon (Ted Pella). The grids were stained with a solution containing 2% (w/v) uranyl formate as previously described^61^.

### nsEM data acquisition and processing

Data were acquired using a Thermo Fisher Scientific Talos L120C transmission electron microscope operating at 120 kV and recorded on a 4k x 4k Thermo Scientific Ceta camera at a nominal magnification of 92000x with a pixel size of 0.158 nm. Leginon^62^ was used to collect αMβ2 wildtype, αMβ2 D54A, or αMβ2:NIF micrographs at a nominal range of 1.5-2.5 µm under focus and a dose of approximately 50 e-/Å2.

Similar processing pipelines were used for all negative stain datasets. All data were processed using cryoSPARC^63^. CTF was estimated using Patch CTF, and initial particles were picked in a reference-free manner using blob picker. The particle picks were subjected to 1-3 rounds of particle curation via iterative 2D classification followed by one final round of 2D classification and 2D class selection for a final particle stack contributing to 2D classes. Three representative classes for each condition were chosen to represent observed phenotypes.

### cryoEM sample preparation

For the αMβ2:NIF ectodomain structure, wildtype αMβ2 protein with NIF in a 2:3 molar ratio was diluted in active buffer (20 mM Tris-HCl pH 7.4, 150 mM NaCl, 1mM MnCl_2_) to a final concentration of 1mg/mL, then incubated for 30 minutes at room temperature prior to dilution in 0.05% (v/v) CHAPS detergent and grid application. For the I domain:NIF structures, wildtype αMβ2 protein with NIF and LM2/1 IgG in a 2:3:4 molar ratio was diluted in either active buffer (20mM Tris-HCl pH 7.4, 150mM NaCl, 1mM MnCl_2_) or storage buffer (20mM Tris-HCl pH 7.4, 150mM NaCl, 1mM CaCl_2_, 1mM MgCl_2_) to a final concentration of 0.2mg/mL, then incubated for 30 minutes at room temperature prior to grid application. For the αMβ2 dimer structure, wildtype αMβ2 ectodomain was incubated with LM2/1 IgG in a 2:3 molar ratio for 30 minutes in active buffer at 0.2mg/mL prior to grid application. For the iC3b structure, αMβ2 D54A was incubated with iC3b in a 2:3 molar ratio in HEPES active buffer, purified via size exclusion chromatography and concentrated to 1 mg/mL. CHAPS was added to 0.05% (v/v) immediately prior to grid application. For C3d complexes, αMβ2 D54A ectodomain with C3d and LM2/1 IgG in a 1:2:2 molar ratio was diluted in active buffer to 0.2mg/mL and incubated at room temperature for 45 minutes prior to grid application. Following dilution and complex formation steps, all samples were frozen with similar conditions. 3µL of protein was applied to Quantifoil grids (EMS) that had been glow-discharged for 30s at 15 mA. The grids were blotted with a Vitrobot Mark IV (ThermoFisher) using a blot time of 3-7s and blot force of 4-5 at 100% humidity and 4°C. Grids were plunge-frozen in liquid ethane cooled by liquid nitrogen. Prior to data collection, grids were stored in liquid nitrogen.

### cryoEM data acquisition and processing

Data collection and processing were performed as previously described ^8^. The details of datasets and processing pipelines are outlined in Table 1, Fig. S7 (αMβ2:NIF structures), Fig. S8 (αMβ2 dimer), and Fig. S9 (αMβ2:iC3b and αMβ2:C3d). All datasets were collected on a Glacios cryo-transmission electron microscope (ThermoFisher) operating at 200 kV and recorded with a Gatan K3 Direct Detection Camera. Automated data collection was carried out using SerialEM^64^. One hundred-frame movies were recorded in super-resolution counting mode at a nominal magnification of 36000x corresponding to a calibrated super-resolution pixel size of 0.561 Å/px. Each dataset was collected with a nominal defocus range of 1.2-1.8 µm under focus and a dose of approximately 50 e^-^/A^2^.

Dose fractionated super-resolution movies were motion-corrected and binned 2×2 by Fourier cropping using MotionCor2^65^ within the RELION^66^ wrapper. From there, motion-corrected micrographs were further processed in cryoSPARC as outlined in each processing pipeline. Briefly, particles were selected using blob picking and subjected to iterative 2D classification and 3D classification. Both *ab initio* and heterogeneous refinement routines (from data-derived initial models) were used for 3D classification. Selected classes were further refined and reconstructed using non-uniform and local refinement. Masks for local refinements were generated using UCSF ChimeraX^67^ and cryoSPARC. Particle polishing was performed using RELION ^68^. Map sharpening was performed using either CryoSPARC or the Cosmic2^69^ server wrapper of DeepEMhancer^70^ with the high resolution setting. Local resolution estimation was performed in cryoSPARC. 3D FSC^71^ plots were generated from https://3dfsc.salk.edu/. All map visualizations were generated and recorded using UCSF ChimeraX. EMDB and EMPIAR identifiers are provided in Table S1.

### Model building

Initial models used for building and refinement are provided in Table S1. Models were built and modified in COOT^72^, with glycans manually added where necessary using the carbohydrate module. Models were then iteratively fit and refined between ISOLDE and PHENIX^73^ using both sharpened and unsharpened maps. A final real space refine job was done for all models. Molecular interactions were determined using the PISA server^74^. Model visualizations were generated and recorded using UCSF ChimeraX. PDB identifiers are provided in Table S1.

### Sequence alignments and phylogenetic analyses

All protein sequence alignments were generated using the default MUSCLE algorithm^75^ and visualized using Geneious Prime. Alignments were further curated both automatically via ClipKIT^76^ and manually to remove large gaps, sequences with low quality, and variable regions uninformative for phylogenetics. Sequence alignments are available as supplemental text files in FASTA format with the following names: Alignment of I domain-containing integrins across representative Olfactores in Fig. 1A (Data S1), Alignment of vertebrate leukocyte I domain integrins in Fig. 1B (Data S2), Alignment of vertebrate beta subunits in Fig. S2D (Data S3). Sequence names are provided as protein names, NCBI accession numbers, Uniprot or ENSEMBL identifiers or Aniseed Transcript IDs.

All phylogenetic trees were generated via the IQ-Tree^77,78^ web server or local installation, allowing for free-rate heterogeneity and using optimized substitution models, and then visualized in FigTree v1.4.4 (https://github.com/rambaut/figtree). Values in tree nodes are presented as “1000 ultrafast bootstrap/SH-aLRT.” Phylogenies were constructed from alignments of the region encompassing the β-propeller, αI domain, and thigh for alpha subunits and the βI domain, hybrid and PSI domains for beta subunits.

### Positive selection analyses

Whole-gene dN/dS calculations and site-specific selection tests were performed using maximum-likelihood estimation with the codeml algorithm in PAML ^18^. Model 0 was used to calculate whole-gene dN/dS. Site-specific positive selection was calculated as previously described^79^ for all tested genes. Briefly, models that either include (models 2, 8) or exclude (model 1, 8a) a category allowing dN/dS>1, indicating positive selection, were compared. Codons with Bayes Empirical Bayes scores above 0.9 for model 8 were highlighted as evolving under positive selection. Codon alignments used for analysis can be found in Data S4.

### Flow cytometry

To validate our deep mutational analysis in a full-length integrin mammalian system, we leveraged conformation-specific antibodies and ligand titration assays paired to flow cytometry. To determine the activation state of wildtype or mutant integrins, we paired a conformation-agnostic antibody for either αM (M1/70, eBioscience) or αL (TS2/4, Biolegend) as an expression control and a β2 antibody specific for the active integrin conformation (m24, Biolegend). ExpiCHO cells were transfected with plasmids encoding wildtype or mutant integrin constructs in a 3:2 α:β ratio in a 6-well plate format according to manufacturer instructions for the “standard” expression. After reaching 7-10 x 10^6^ cells/mL, cells were split to 6 x 10^6^ cells in a 2mL volume per well, transfected, fed following a 24 hour incubation and harvested for flow cytometry 40-48 hours post transfection. For conformation assays 50µL per well of cell volume were distributed in a 96-well plate, pelleted at 500xg for 5 minutes, washed twice with room temperature TBS, resuspended in 100µL of inactive buffer (20mM Tris-HCl pH 7.4, 150mM NaCl, 5mM CaCl_2_), and incubated for 30 minutes at 37°C with gentle rotation. 1µL of each antibody was added to each well, then cells were incubated for another hour with gentle rocking at 37°C. Cells were washed twice with ice-cold inactive buffer, resuspended in 100µL of ice-cold inactive buffer, and analyzed in the Fred Hutchinson Cancer Center Flow Cytometry shared resource facility. For αM assays the β2 D54A mutant was used to prevent trans-homodimer outcompetition.

A similar workflow was performed for ligand-binding assays, but instead of m24 antibody an anti-HIS antibody (Genscript) was used to detect bound ligand. Cells were transfected, grown, and harvested in the same manner as the conformation test. Following plating and TBS washes, cells were resuspended in 100µL of room temperature integrin active buffer, incubated for 30 minutes at 37°C with gentle rotation, then transferred to a plate containing a 10-fold dilution series of respective ligand (ICAM-1 for αLβ2 and C3d or NIF for αMβ2) in active buffer. Following a 1 hour 37°C incubation, cells were washed twice with ice-cold integrin active buffer, resuspended in ice-cold active buffer with 0.25µL of each antibody per well, and incubated for another hour with gentle rocking at 4°C. Cells were washed twice with ice-cold storage buffer, resuspended in 100µL of ice-cold active buffer, and analyzed in the Fred Hutchinson Cancer Center Flow Cytometry shared resource facility.

For all conditions a negative transfection control was used to determine single cell gates, followed by single-antibody controls to determine fluorescence. Data were analyzed via FlowJo first gating for single cells, then FITC-positive cells (for protein expression), and/or APC/647-positive cells (for either open conformation or ligand-bound). The ratio of APC/647-positive cells within the parent FITC-positive gate was plotted in PRISM (GraphPad).

### Mutant library construction

The complete library construction pipeline was adapted from previous work on Coronavirus spike-ACE2 interactions^23^. Codon-optimized αI domain constructs were ordered as G-blocks (IDT) and cloned into a galactose-inducible centromeric yeast display plasmid (ADDGENE), replacing the RBD sequence with the integrin domain sequence. The αL I domain was stabilized in a high-affinity state with the K287C/K294C^80^ disulfide bond, and the αM I domain was stabilized with a similar Q163C/Q309C^81^ mutation. These were referred to as “wildtype” controls for the purposes of the deep mutational scanning assay. These “wildtype” plasmids can be found at https://github.com/jeremyahollis/aLb2_ICAM1_dms/blob/main/LFA1HADisplay.dna and https://github.com/jeremyahollis/amb2_dms/blob/main/MAC1HADisplay.dna. From these, single site saturation mutagenesis libraries for the entire αL and αM I domains were produced by Genscript and delivered as dsDNA fragments, allowing for wildtype and synonymous sequences, with flanking sequences for subsequent library assembly. A sample αL sequence is given below with uppercase letters denoting the mutated region. tctgcaggctagtggtggaggaggctctggtggaggcggccgcggaggcggagggtcggctagccatatgGGCAACGTGGATCTGGTGTTCCTGTTTGACGGCTCCATGTCTCTGCAGCCTGATGAGTTTCAGAAGATCCTGGATTTCATGAAGGACGTGATGAAGAAGCTGTCCAATACCTCTTATCAGTTTGCCGCCGTGCAGTTCAGCACATCCTACAAGACCGAGTTCGACTTCAGCGACTATGTGAAGAGAAAGGACCCCGATGCCCTGCTGAAGCACGTGAAGCACATGCTGCTGCTGACCAACACATTCGGCGCCATCAATTACGTGGCCACCGAGGTGTTTCGCGAGGAGCTGGGAGCAAGGCCTGACGCAACAAAGGTGCTGATCATCATCACAGATGGCGAGGCCACCGACTCTGGCAACATCGATGCCGCCAAGGACATCATCAGGTATATCATCGGCATCGGCAAGCACTTCCAGACAAAGGAGAGCCAGGAGACCCTGCACAAGTTTGCCAGCAAGCCCGCCTCCGAGTTTGTGTGTATCCTGGATACCTTCGAGTGTCTGAAGGACCTGTTTACAGAGCTGCAGAAGAAGATCTACctcgaggggggcggttccgaacaaaagcttatttctgaagaggacttgtaatagagatctgataacaacagtgtagatgtaacaaaatcgactttgttcccactgtacttttagctcgtacaaaatacaatatacttttcatttctccgtaaacaacatgttttcccatgtaatatccttttctatttttcgttccgttaccaactttacacatactttatatagctattcacttctatacactaaaaaactaagacaattttaattttgctgcctgccatatttcaatttgttataaattcctataatttatcctattagtagctaaaaaaagatgaatgtgaatcgaatcctaagag aatt

From these libraries, a randomized N16 barcode and illumina sequencing handles were appended to each fragment via PCR^23^. This barcoded fragment sequence for αL is given below.

tctgcaggctagtggtggaggaggctctggtggaggcggccgcggaggcggagggtcggctagccatatgGGCAACGTGGATCTGGTGTTCCTGTTTGACGGCTCCATGTCTCTGCAGCCTGATGAGTTTCAGAAGATCCTGGATTTCATGAAGGACGTGATGAAGAAGCTGTCCAATACCTCTTATCAGTTTGCCGCCGTGCAGTTCAGCACATCCTACAAGACCGAGTTCGACTTCAGCGACTATGTGAAGAGAAAGGACCCCGATGCCCTGCTGAAGCACGTGAAGCACATGCTGCTGCTGACCAACACATTCGGCGCCATCAATTACGTGGCCACCGAGGTGTTTCGCGAGGAGCTGGGAGCAAGGCCTGACGCAACAAAGGTGCTGATCATCATCACAGATGGCGAGGCCACCGACTCTGGCAACATCGATGCCGCCAAGGACATCATCAGGTATATCATCGGCATCGGCAAGCACTTCCAGACAAAGGAGAGCCAGGAGACCCTGCACAAGTTTGCCAGCAAGCCCGCCTCCGAGTTTGTGTGTATCCTGGATACCTTCGAGTGTCTGAAGGACCTGTTTACAGAGCTGCAGAAGAAGATCTACctcgaggggggcggttccgaacaaaagcttatttctgaagaggacttgtaatagagatctgataacaacagtgtagatgtaacaaaatcgactttgttcccactgtacttttagctcgtacaaaatacaatatacttttcatttctccgtaaacaacatgttttcccatgtaatatccttttctatttttcgttccgttaccaactttacacatactttatatagctattcacttctatacactaaaaaactaagacaattttaattttgctgcctgccatatttcaatttgttataaattcctataatttatcctattagtagctaaaaaaagatgaatgtgaatcgaatcctaagagaattaatgatacggcgaccaccgagatctacactctttccctacacgacgctcttccgatctNNNNNNNNNNNNNNNNgcggccgcgagctccaattcgccctatagtgagtcgtattacaattcactgg

These barcoded fragments were introduced to NotI/SacI-digested parental plasmids via HiFi assembly, leading to a final plasmid library. The library maps can be found at https://github.com/jeremyahollis/aLb2_ICAM1_dms/blob/main/Lfa1HAIdisplayLibrary.dna and https://github.com/jeremyahollis/amb2_dms/blob/main/Mac1HADisplayLibrary.dna. This plasmid pool was heat-shock transformed in duplicate for each integrin domain into competent DH5α cells (NEB) and plated at 10-fold dilutions onto ampicillin-containing LB plates. Colonies were scraped at an estimated 50000 cfu bottleneck, plasmid purified, and transformed into the AWY101 surface display *S. cerevisiae* strain^82^ at library scale^83^. Yeast were outgrown, frozen in 18 OD/mL aliquots, and stored at −80°C. To link N16 barcodes to codon variants, we performed PacBio long-read sequencing of plasmids miniprep-prepared from bacteria as described previously23. The resulting reads may be found in the NCBI SRA under BioProject PRJNA1529297, BioSample SAMN63137197 (αL library) and BioProject PRJNA1529294, BioSample SAMN63137004 (αM library). Circular consensus sequence reads were processed and quality-controlled using alignparse^84^. For each library we obtained at least one barcode per possible variant, with the vast majority sampled at least twice. The computational pipeline for PacBio sequence processing may be found at https://github.com/jeremyahollis/aLb2_ICAM1_dms/blob/main/aL_Idom_DMS_CCSparse.ipynb (αL library) and https://github.com/jeremyahollis/amb2_dms/blob/main/aM_Idom_DMS_CCSparse.ipynb (αM library). The tables linking barcodes to variants are available at https://github.com/jeremyahollis/aLb2_ICAM1_dms/blob/main/codon_variant_table_aLIHA.csv (αL library) and https://github.com/jeremyahollis/amb2_dms/blob/main/codon_variant_table_aMIHA.csv (αM library).

### Deep mutational scanning for integrin-ligand binding affinity

The complete deep mutational scanning pipeline (TiteSeq) was adapted from previous work on Coronavirus spike-ACE2 interactions^23^. The assay couples a titration experiment of the library yeast pool with ligand to FACS, sorting into bins based on ligand fluorescence. All titration experiments were performed in duplicate using the replicate libraries for each integrin domain, and R-squared values for replicates are provided in supplemental figures which tended to show concordance between libraries. For streamlining analysis and presentation only library 2 for each experiment is shown in figures, although the data for all replicates are provided in online repositories for completeness.

To select for yeast clones expressing I domain variants, a “pre-sort” was done for each library in which yeast were sorted based on the C-terminal Myc tag encoded in the I domain expression construct. Frozen yeast libraries were thawed and outgrown for 8-10 hours in SDCAA media, back-diluted to 0.67 OD600 in SGCAA to induce I domain expression, and incubated at room temperature overnight with gentle rotation. Control yeast strains with wildtype domains were grown in a similar manner. Following 16-18 hours of induction, yeast were washed in TBSM-BSA (20mM Tris-HCl pH 7.4, 150mM NaCl, 1mM MnCl_2_, 0.2mg/mL BSA), and labeled with 1:100 FITC anti-Myc antibody to label expressed I domains for 1 hour at 4°C. Yeast were then washed twice with ice-cold TBSM-BSA and resuspended in cold TBSM (20mM Tris-HCl pH 7.4, 150mM NaCl, 1mM MnCl_2_) for FACS sorting. Cells were binned on singletons then on FITC. Approximately 20 million FITC+ cells were sorted into collection media (SDCAA+1%BSA), pelleted, and grown overnight in 5mL SDCAA + pen-strep. These outgrowths were frozen in 18OD/mL and stored at −80°C as “FITC+ libraries” for subsequent TiteSeq processing.

TiteSeq was performed as previous^23^. Control strains or FITC+ libraries were thawed and outgrown, induced for I domain expression, and washed in the same way as full libraries. Following this, libraries were split into 10-OD aliquots and rotated overnight at room temperature with varying half-log titration series of ligand as well as no-ligand and saturating-ligand concentrations for wildtype control strains. The next morning yeast were washed twice with ice-cold TBSM-BSA and incubated at 4°C for 1 hour with 1:100 FITC anti-Myc and 1:200 iFluor647 anti-HIS antibodies. Cells were then washed twice and resuspended in TBSM for FACS. For each ligand concentration at least 7 million single FITC+ cells were sorted into four different ligand fluorescence bins. These cells were outgrown overnight in 1mL SDCAA + pen-strep in a 96-well plate. These outgrowths were then plasmid miniprepped using a Zymo 96-well yeast miniprep kit per manufacturer instructions, with the exception of an extended (3 hour) zymolase treatment and single −80°C freeze/thaw cycle prior to the kit lysis step. The N16 barcodes were then PCR amplified from the miniprep pools with an additional appended barcode for Illumina multiplexing and submitted for Illumina NovaSeq sequencing. The demultiplexed reads can be found in the SRA under BioProject PRJNA1529297, BioSample SAMN63166293 (αL:ICAM-1 TiteSeq) and BioProject PRJNA1529297, BioSample SAMN63164888 (αM:C3d TiteSeq), BioSample SAMN63165843 (αM:LGH TiteSeq), or BioSample SAMN63166063 (αM:NIF TiteSeq).

Demultiplexed N16 barcode reads were matched to library variants using the dms_variants tool (https://github.com/jbloomlab/dms_variants), providing a counts value of variant in each FACS bin across all concentrations. These counts were subsequently weighted from the total number of reads in each bin to the number of cells sorted into each bin. The amount of ligand binding for each variant at all ligand concentrations was calculated as a mean bin based on the distribution of counts across all bins. A binding constant (*K*_D_) was calculated using a non-cooperative Hill equation as in^23^, with values limited to avoid extreme fits as appropriate. These binding constants were then normalized on a (min,0,max:-1,0,1) scale for presentation and comparison as this study focuses on relative increases or decreases in affinity as opposed to absolute values. The computational pipelines for these analyses as well as for generating heatmaps and supporting figures may all be found at https://github.com/jeremyahollis/aLb2_ICAM1_dms and https://github.com/jeremyahollis/amb2_dms.

### Structure and data visualization

Pipelines for generating deep mutational scanning data can be found at https://github.com/jeremyahollis, as well as for generating difference maps between normalized DMS datasets. Structures displaying the average effect of all mutations per-site were generated using the mutationscores command in UCSF ChimeraX. Sequence conservation was plotted via “color byattribute.” All cryoEM map and model visualizations were generated in UCSF ChimeraX. Graphs for DMS validation experiments were generated using PRISM.

## Acknowledgements

Funding for this research was supported by the National Institutes of Health under grant R35GM147414 (to M.G.C.). This work was, in part, funded by a National Science Foundation Graduate Research Fellowship and NIH T32GM008268 (J.A.H.) and a Pew Biomedical Scholars award (M.G.C.). This research was supported by P. Neiman and the Translational Data Science Integrated Research Center awards from the Fred Hutch Cancer Center (to J.A.H.). This research was supported by NIH P30CA015704 of the Fred Hutch/University of Washington/Seattle Children’s Cancer Consortium, which includes the Genomics & Bioinformatics (RRID:SCR_022606), Electron Microscopy (RRID:SCR_022611), and Flow Cytometry (RRID:SCR_022613) shared resources. H.S.M. is an investigator of the Howard Hughes Medical Institute. The funders played no role in study design, data collection, interpretation, or the decision to publish this study. We thank members of the Campbell and Malik labs for valuable insight and discussion, and Thamiya Vasanthakumar, Eva Alleman, and Maria Toro Moreno for critical reading of the manuscript. We thank Tyler Starr for providing resources and insight early in the project planning period.

## Author Contributions

Conceptualization: J.A.H., H.S.M and M.G.C. Methodology: J.A.H., Z.W, H.S.M and M.G.C. Validation: J.A.H., Z.W., R.W., A.K., H.S.M and M.G.C. Formal analysis: J.A.H., Z.W., R.W., A.K., H.S.M and M.G.C. Investigation: J.A.H., Z.W., R.W., A.K., H.S.M and M.G.C. Resources: J.A.H., Z.W., R.W., A.K., H.S.M and M.G.C. Data curation: J.A.H., Z.W., R.W., H.S.M and M.G.C. Writing—original draft: J.A.H., H.S.M and M.G.C. Writing—review and editing: J.A.H., Z.W., R.W., A.K., H.S.M and M.G.C. Visualization: J.A.H., Z.W., R.W., A.K., H.S.M and M.G.C. Supervision: J.A.H., H.S.M and M.G.C. Project administration: H.S.M and M.G.C. Funding acquisition: J.A.H., H.S.M and M.G.C.

## Data Availability

All raw data are publicly available. Raw sequencing is available at the NCBI Sequence Read Archive (SRA) under BioProjects PRJNA1529297 (αL:ICAM-1 TiteSeq) and PRJNA1529297 (αM TiteSeqs). Workbooks containing files and code used for sequence data analysis and visualization can be found on GitHub at https://github.com/jeremyahollis/aLb2_ICAM1_dms and https://github.com/jeremyahollis/amb2_dms. Variant data have been deposited in MaveDB under accessions XXXX. All generated atomic protein models, cryo-EM density maps, and motion-corrected micrographs have been deposited in the Protein Databank (PDB), Electron Microscopy Databank (EMDB), and Electron Microscopy Public Image Archive (EMPIAR), respectively. The αMβ2:NIF structures are assigned PDB XXXX, EMDB 78996, EMPIAR 13985 (open ectodomain), PDB XXXX, EMDB 78994, EMPIAR 13986 (open I domain), and PDB XXXX, EMDB 78995, EMPIAR 13987 (closed I domain). The αMβ2 homodimer structure is assigned PDB XXXX, EMDB 78993, and EMPIAR 13989. The αMβ2:iC3b structure is assigned PDB XXXX, EMDB 78992, and EMPIAR 13988. The αM I domain:C3d structure is assigned PDB XXXX, EMDB 78991, and EMPIAR 13990. Sequences with accompanying protein alignments for evolutionary analyses are provided as supplemental data files. All other data needed to evaluate the conclusions in the paper are present in the paper and/or the Supplementary Materials.

