## Supplemental Figures for "Integrin receptors evolve promiscuity by enhancing avidity beyond entrenched interfaces"

### Supplemental Information

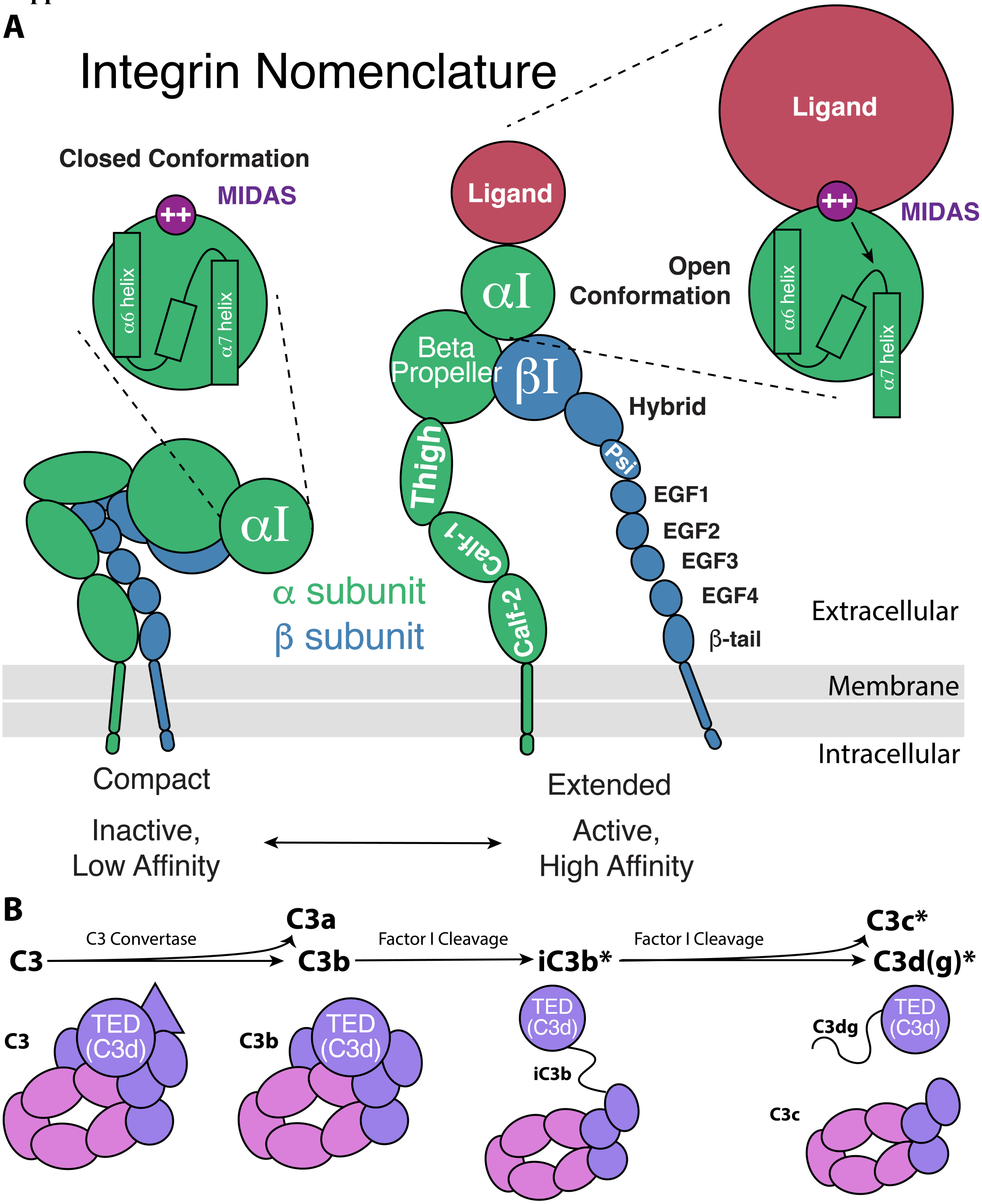


**Figure S1. Integrin and complement nomenclature and activation. A.** A schematic of the molecular mechanism by which the αI domain allosterically links ligand binding to integrin structural activation. **B.** The major steps of the alternative complement cascade[85] which produces the major αM ligand iC3b. Asterisks indicate fragments capable of binding αMβ2.

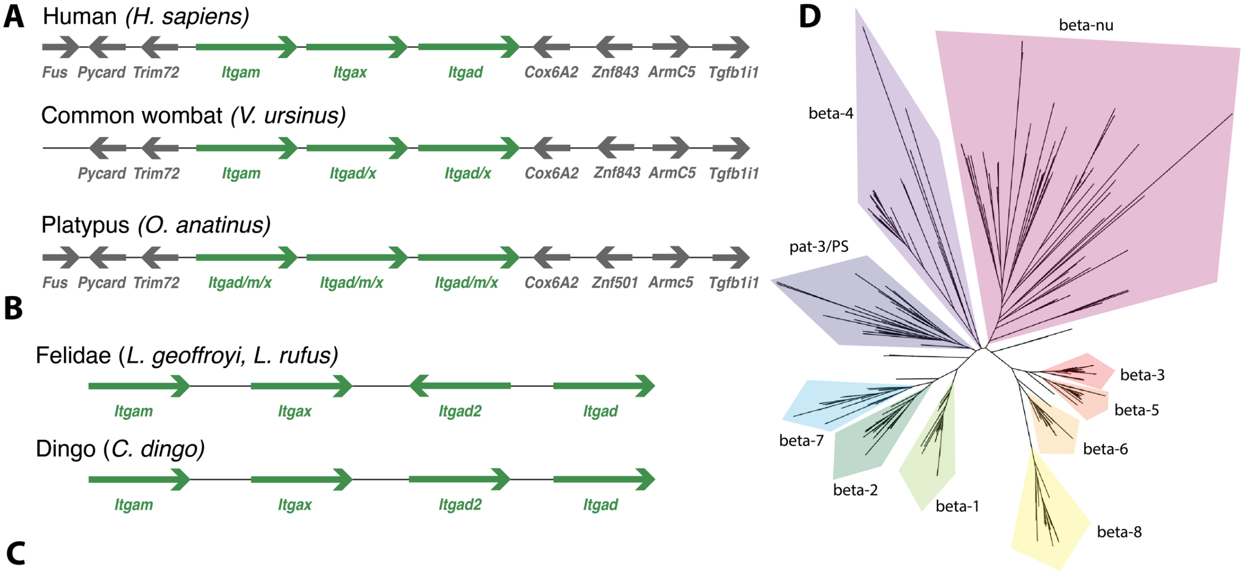


**C**

| Gene | M8 which sites have BEB >=0.9 |
| --- | --- |
| Primate alpha10 | noneOver_0.9 |
| Primate alpha11 | noneOver_0.9 |
| Primate alpha1 | 5_R_0.978,24_G_0.974,553_L_0.961,1042_N_0.960,1079_M_0.902,1083_V_0.951,1114_Q_0.980 |
| Primate alpha2 | 896_Q_0.903 |
| Primate alphaD | noneOver_0.9 |
| Primate alphaE | 216_V_0.988,221_Q_0.951,816_R_0.925,853_L_0.963,874_V_0.980,904_C_0.908 |
| Primate alphaL | noneOver_0.9 |
| Primate alphaM | 165_H_0.999,208_N_0.968,223_L_0.992,295_E_0.995,440_T_0.982,695_P_0.907,696_H_1.000,848_R_0.972,991_T_0.920,1138_A_0.966 |
| Primate alphaX | 102_P_0.910,213_K_0.980,215_Q_1.000,240_Q_0.975,242_F_0.962,254_H_0.937,255_R_0.953,312_R_0.907,590_A_0.920,678_R_0.966 |
| Cichlid alpha10 | noneOver_0.9 |
| Cichlid alpha11a | noneOver_0.9 |
| Cichlid alpha11b | 793_D_0.969,795_E_0.968,877_V_0.930 |
| Cichlid alpha1 | 242_N_0.980,246_D_0.988,988_K_0.983,1037_N_0.985,1083_P_0.989,1093_E_0.961,1195_I_0.983 |
| Cichlid alpha2 | noneOver_0.9 |
| Cichlid alphaMDX_1140aas | 72_P_0.956, 73_P_0.960, 167_S_0.978, 199_S_0.999,201_I_0.997, 231_A_0.999, 271_T_0.996, 522_A_0.986 |
| Murine alpha10 | 413_Q_0.948,685_T_0.982,697_H_0.959 |
| Murine alpha11 | 593_M_0.941,1091_R_0.913 |
| Murine alpha1 | noneOver_0.9 |
| Murine alpha2 | 252_L_0.977,254_D_0.915,271_F_0.949 |
| Murine alphaD | 272_D_0.964 |
| Murine alphaE | 290_N_0.983,960_E_0.915,1138_L_0.958 |
| Murine alphaL | 268_K_0.918 |
| Murine alphaM | 310_G_0.963,483_V_0.917,657_A_0.902,659_L_0.950,702_R_0.946,724_A_0.956,849_E_0.935,862_K_0.951,1003_H_0.926 |
| Murine alphaX | 134_R_0.960,169_G_0.999,197_K_0.996,199_R_0.909,218_D_0.918,221_E_0.998,224_G_0.998,264_K_1.000,267_K_0.938,295_K_0.998,296_E_0.974,308_R_0.987,783_-_0.900,843_-_0.956,885_-_0.939,889_-_0.958,960_-_0.998,1205_-_0.908 |

**Figure S2. Rapid evolution of a subset of integrin α subunits. A.** The genomic neighborhood of the region encompassing the ITGAD/M/X genes in mammals. Genes are arranged in tandem, facilitating unequal crossing over and genetic turnover. **B.** Genes in the mammalian αD/M/X clade have duplicated in tandem multiple times. **C.** Expanded PAML positive selection analyses of I domain-containing integrin genes in murine, cichlid, and primate genomes. Full model comparisons and likelihood ratio tests are given in Table S2. **D.** Phylogenetic analysis of beta integrin genes indicates concordance across the vertebrate phylogeny, unlike that of the alpha subunits. Node labels and scale bar as in Fig. 1A. Pat-3 and beta-nu refer to invertebrate-expanded beta integrin clades.

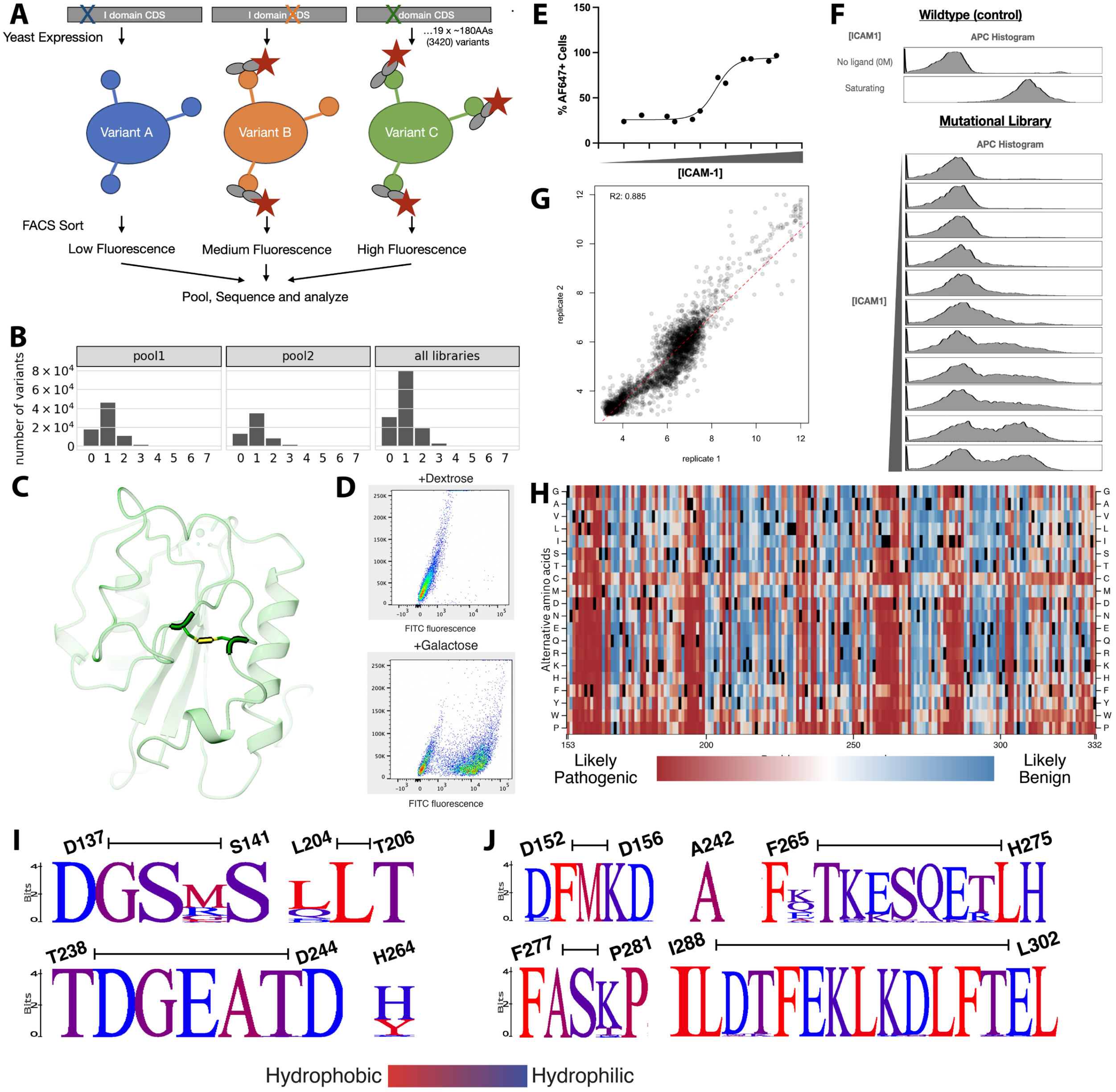


**Figure S3. A high-throughput yeast display assay to quantify the effects of mutations across the αL I domain.** **A.** A schematic of the TiteSeq workflow which couples mutational analysis to ligand binding via flow cytometry and Illumina sequencing. **B.** Mutational distributions of each replicate pool (library) for the αL I domain. Both libraries recovered 100% of possible missense substitutions. **C.** Predicted structure indicating the approximate placement of the stabilizing K287C/K294C disulfide bond. The αL structure (left) is adapted from[80]. **D.** A representative flow plot showing inducible surface expression of the αL I domain upon galactose induction. **E.** A ligand titration experiment showing an increased binding of ICAM-1 to the yeast-displayed isogenic αL I domain with increasing ICAM-1 concentration. **F.** Representative flow data from the wild-type (left) and αL library (right) showing a shift in APC ligand fluorescence upon increasing titration of ligand. Horizontal lines indicate the four FACS bins. **G.** Correlation plot of ligand affinity values between the two replicate αL libraries (Pearson $R^2 = 0.885$). **H.** AlphaMissense data for the αL I domain. Black residues are the wild-type. **I.** Logo plots representing the conservation of key residues at the αL: ICAM-1 interface across the vertebrate αL alignment. Residues are largely strictly conserved, and those that aren’t have natural substitutions with relatively benign mutational effects. **J.** Logo plots show residues involved in allosteric communication are nearly strictly conserved in mammals, similar to those at the αL: ICAM-1 interface.

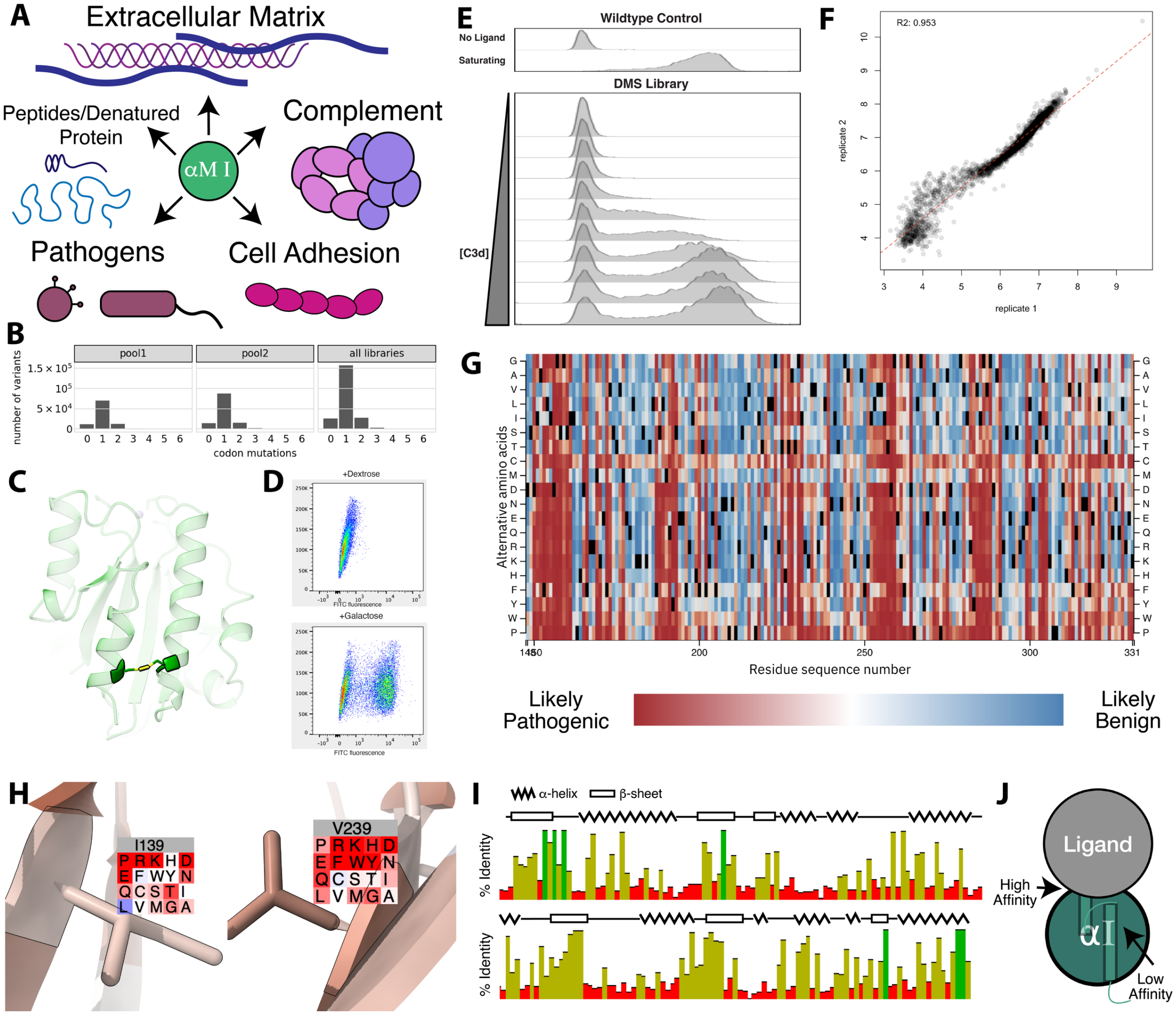


**Figure S4. The mutational constraints of the αMβ2:C3d interaction.** **A.** The αM I domain binds a range of structurally and functionally distinct ligands. **B.** Mutational distributions of each replicate pool (library) for the αM I domain. Both libraries recovered 100% of possible missense substitutions. **C.** Predicted structure indicating the approximate placement of the stabilizing Q163C/Q309C disulfide bond. The αM structure (left) is adapted from [81]. **D.** A representative flow plot showing inducible surface expression of the αM I domain upon galactose induction. **E.** Representative flow data from the wild-type (top) and αM library (bottom) showing a shift in APC ligand fluorescence upon increasing titration of ligand. **F.** Correlation plot of ligand affinity values between the two replicate αM libraries (Pearson $R^2 = 0.953$). **G.** AlphaMissense data for the αM I domain. Black residues are the wild-type. **H.** Buried residues in the αM core have limited mutational plasticity, which has been evolutionarily sampled in αL paralogs. **I.** Conservation values from an alignment of all leukocyte I domains across vertebrates. Secondary structure tends to be more, but not completely, constrained. **J.** A model for how I domains generally optimize high affinity at the ligand interface and low affinity at the allosteric site.

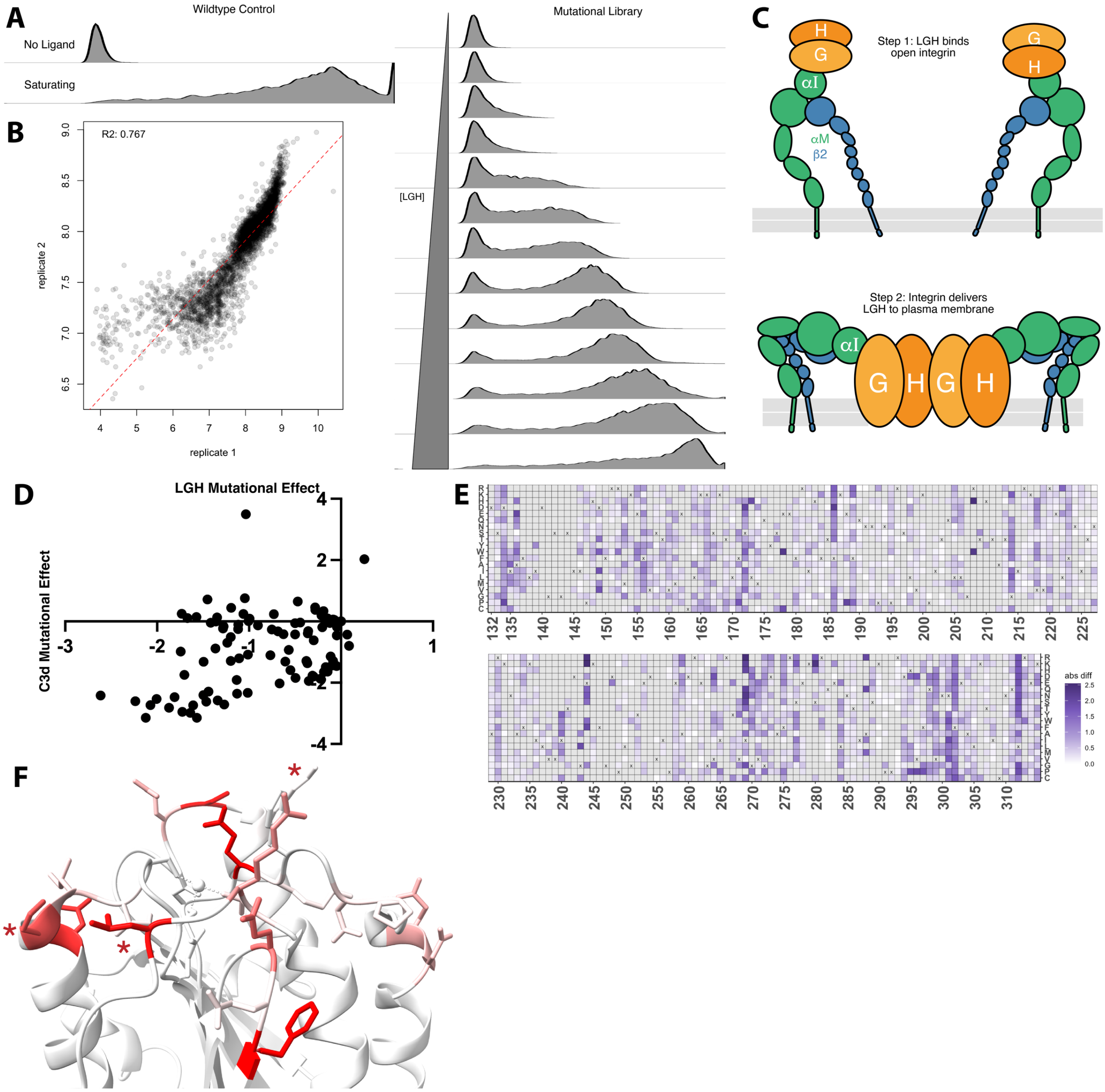


**Figure S5. The mutational constraints of the αMβ2:LGH interaction.** **A.** Representative flow data from the wild-type (left) and αM library (right) showing a shift in APC ligand fluorescence upon increasing titration of ligand. **B.** Correlation plot of ligand affinity values between the two replicate αM libraries (Pearson $R^2 = 0.767$). **C.** The molecular model for how LGH binds integrin in the open conformation, then forms an active cytolytic pore upon integrin shifting to the closed conformation, adapted from [38]. **D.** A correlation plot of the mutational effect at shared charged interface residues between LGH (x-axis) and C3d (y-axis). **E.** A difference map showing the absolute difference between normalized binding affinity scores between C3d and LGH mutational scanning datasets. Gray boxes indicate that the sign of the value did not change. **F.** Differential mutational values between C3d and LGH mapped onto ligand-binding residues in the active αM I domain structure. A redder color indicates a larger sum mutational difference between the two ligands; asterisks indicate residues under positive selection in primates (Fig. 1D).

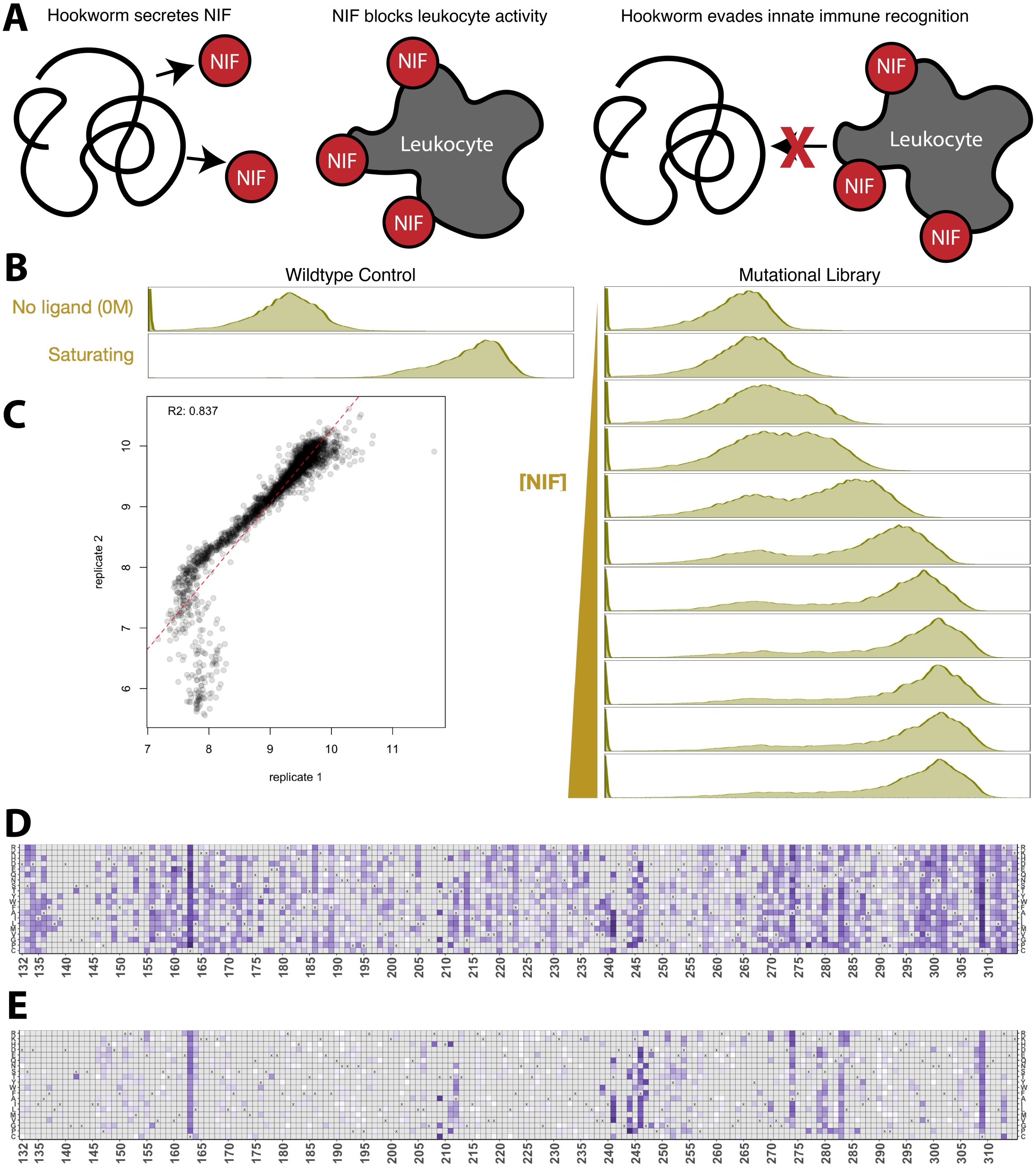


**Figure S6. The mutational constraints of the αMβ2: NIF interaction. A.** Representative flow data from the wild-type (top) and αM library (bottom) showing a shift in APC ligand fluorescence upon increasing titration of ligand. **B.** Correlation plot of ligand affinity values between the two replicate αM libraries (Pearson $R^2 = 0.867$). **C.** A schematic for how hookworm evades immune detection via steric blockade of host leukocytes. **D-E.** Difference maps showing the absolute difference between normalized binding affinity scores between (D) C3d and NIF and (E) LGH and NIF mutational scanning datasets. Gray boxes indicate that the sign of the value did not change.

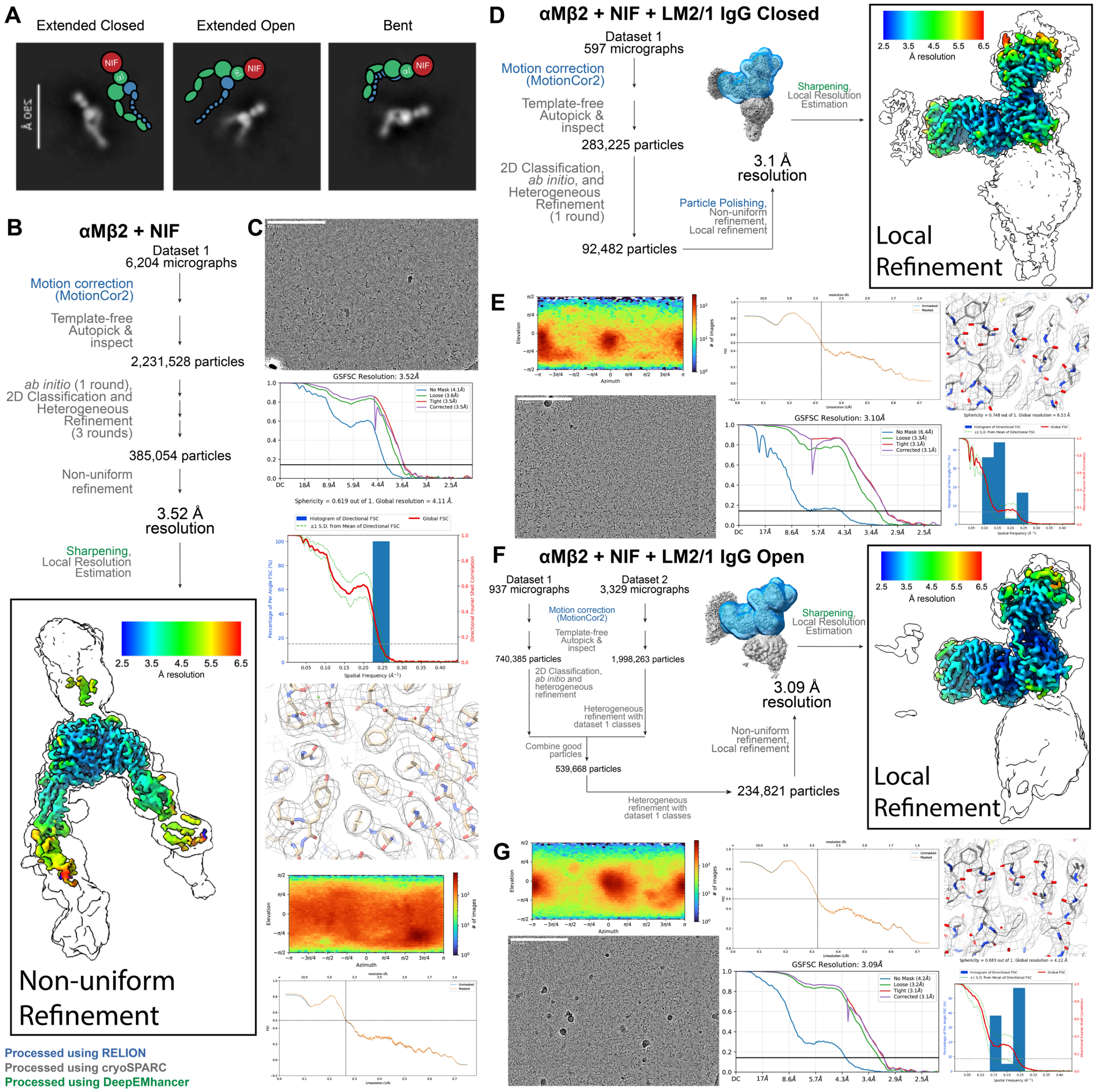


**Figure S7. Structural determination of the αMβ2: NIF interaction. A.** Negative stain 2D class averages of the αMβ2 ectodomain in various conformations bound to NIF. **B.** A data processing workflow for the NIF-bound αMβ2 ectodomain cryoEM structure. **C.** Validation metrics for the NIF-bound αMβ2 ectodomain cryoEM structure. Top to bottom: representative micrograph, GSFSC plot, 3DFSC plot, representative map-model fit, orientational distribution plot, map-model correlation plot. **D.** A data processing workflow for the NIF-bound αM I domain cryoEM structure in physiological ($Ca^{2+}/Mg^{2+}$) buffer. **E.** Validation metrics for the NIF-bound αM I domain cryoEM structure in physiological buffer. Top row: Orientational distribution plot, map-model correlation plot, representative map-model fit. Bottom row: Representative micrograph, GSFSC plot, 3DFSC plot. **F.** A data processing workflow for the NIF-bound αM I domain cryoEM structure in active ($Mn^{2+}$) buffer. **G.** Validation metrics for the NIF-bound αM I domain cryoEM structure in active buffer. Top row: Orientational distribution plot, map-model correlation plot, representative map-model fit. Bottom row: Representative micrograph, GSFSC plot, 3DFSC plot. Scale bar in A is 290 Å; scale bars in C, E, and G micrographs are 175nm.

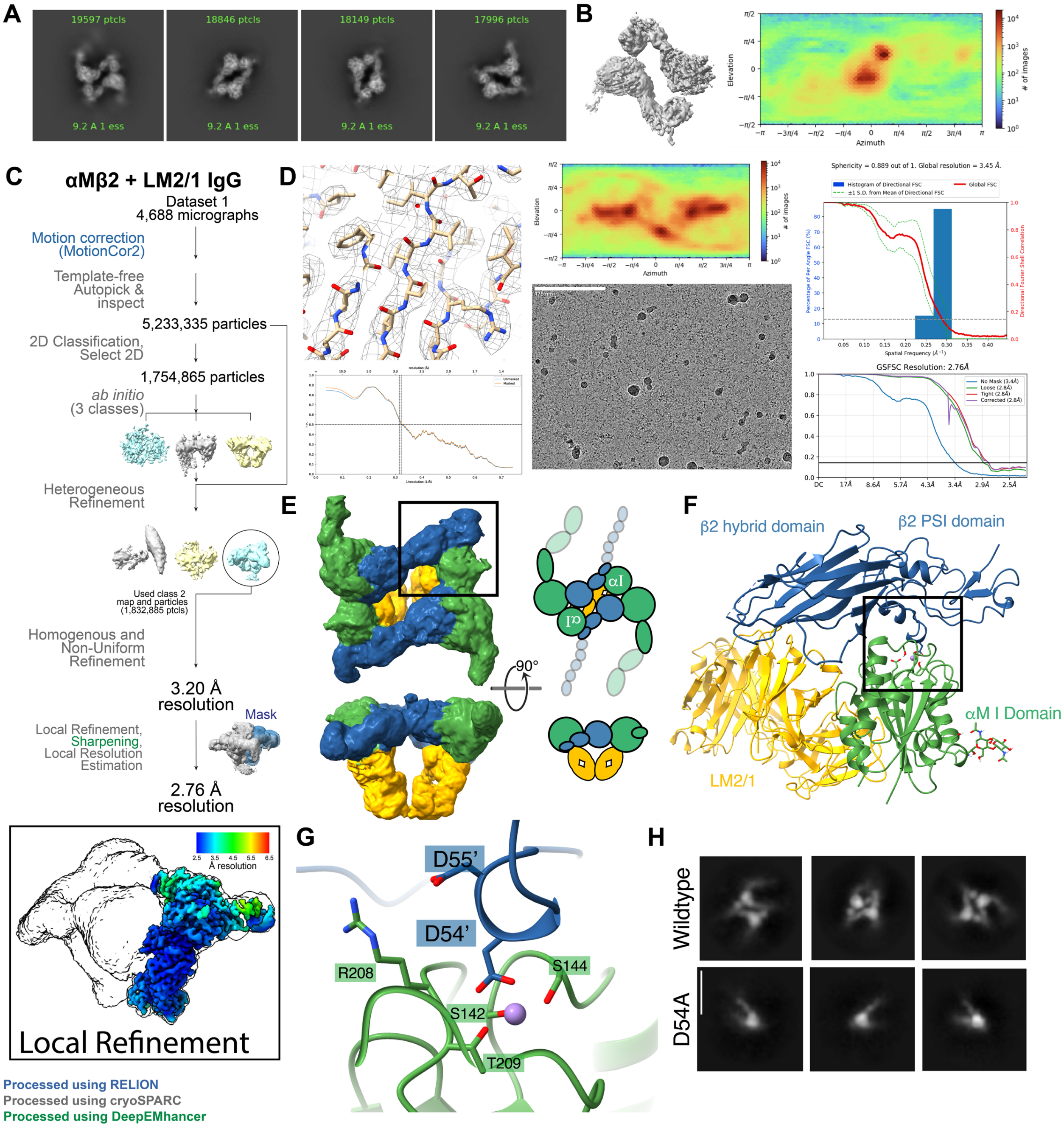


**Figure S8. Structural determination of the αMβ2 dimer. A.** 2D class averages of cryoEM data from the αMβ2 ectodomain dimer without added antibody. **B.** Reconstruction (left) and orientational distribution (right) from αMβ2 ectodomain dimer alone lead to a map without near-atomic features, reflecting strong preferred orientation. **C.** A data processing workflow for the LM2/1 IgG-bound αMβ2 ectodomain dimer cryoEM structure. **D.** Validation metrics for the LM2/1 IgG-bound αMβ2 ectodomain dimer cryoEM structure (2.8 Å). Top row: Representative map-model fit, orientational distribution plot, 3DFSC plot. Bottom row: Map-model correlation plot, representative micrograph, GSFSC plot. **E.** The full, low-threshold LM2/1 IgG-bound αMβ2 ectodomain dimer cryoEM structure; box indicates region used for local refinement. **F.** Molecular model of the local refinement structure; box indicates region of focus for panel G. **G.** The prime β2 subunit coordinates the αM MIDAS in the dimer structure via β2′ D54. H. 2D averages of the wild-type and D54A αMβ2 ectodomain suggest that breaking the MIDAS interaction is sufficient to abolish homodimerization. Scale bar in D is 175nm, scale bar in H is 290Å.

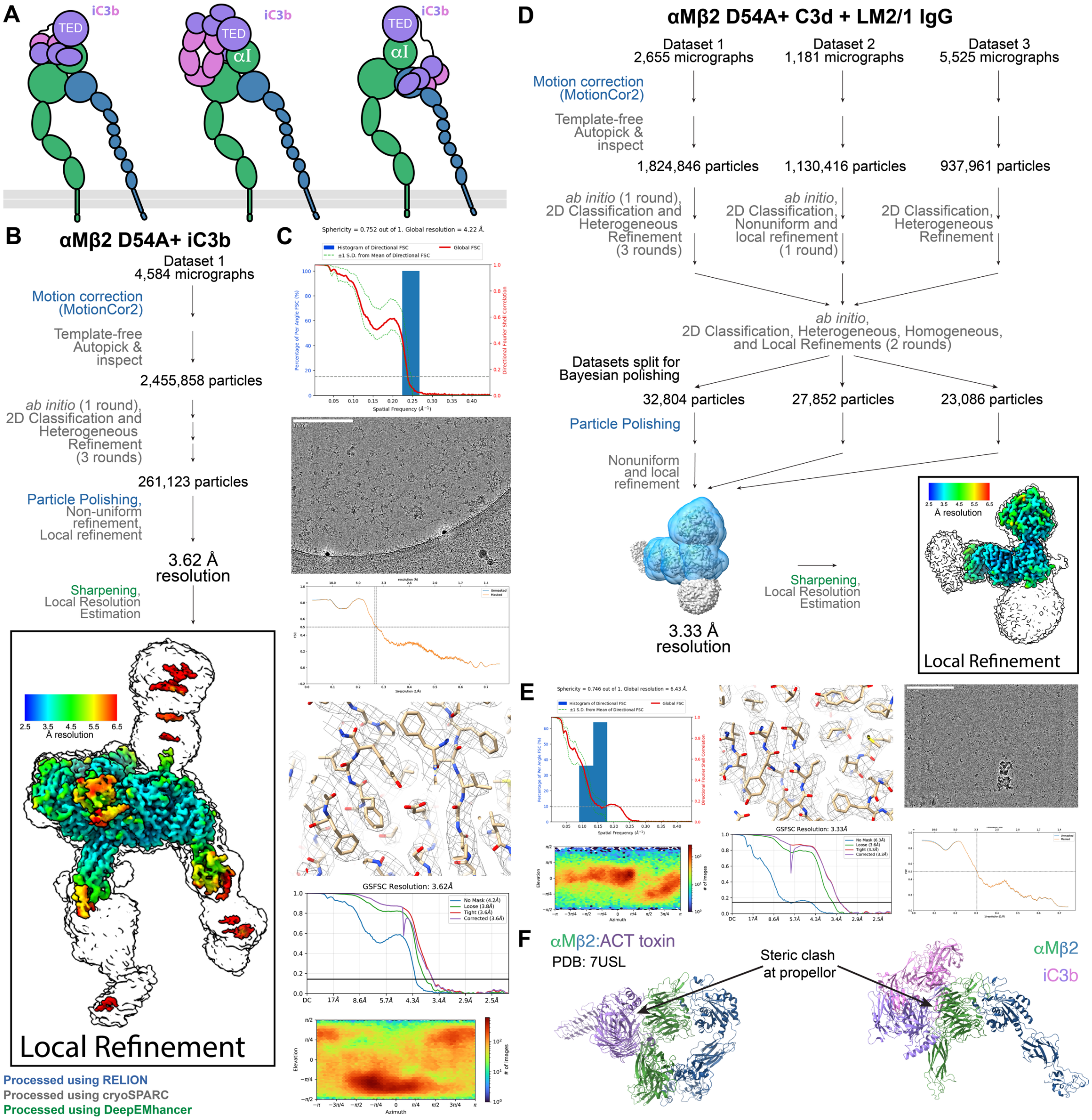


**Figure S9. Structural determination of the αMβ2:iC3b interaction. A.** Different proposed models for the molecular interface between αMβ2 and iC3b from [32,34,86]. **B.** A data processing workflow for the αMβ2 ectodomain: iC3b cryoEM structure. **C.** Validation metrics for the αMβ2 ectodomain: iC3b cryoEM structure. Top to bottom: 3DFSC plot, representative micrograph, map-model correlation plot, representative map-model fit, GSFSC plot, orientational distribution plot. **D.** A data processing workflow for the LM2/1 IgG-bound αM I domain cryoEM structure in complex with C3d. **E.** Validation metrics for the LM2/1: αM I domain: C3d structure. Top row: 3DFSC plot, representative map-model fit, representative micrograph. Bottom row: Orientational distribution plot, GSFSC plot, map-model correlation plot. **F.** A steric clash between ACT toxin (Bordetella adenylate cyclase toxin, PDB 7P6Q) and iC3b would prevent simultaneous binding at the αM beta-propeller. The scale bar in C and D is 175nm.

**Table S1. Collection, refinement and validation statistics for cryoEM density maps and models.** Collection details for all cryoEM maps presented in the text are shown above, and validation statistics for the models subsequently generated from those maps are shown below.

| | αMβ2:NIF ectodomain<br>PDB:XXXX<br>EMDB:78996<br>EMPIAR: 13985 | αMβ2:LM2/1: NIF open I domain<br>PDB:XXXX<br>EMDB:78994<br>EMPIAR: 13986 | αMβ2:LM2/1: NIF closed I domain<br>PDB:XXXX<br>EMDB:78995<br>EMPIAR: 13987 | αMβ2:LM2/1 Dimer<br>PDB:XXXX<br>EMDB:78993<br>EMPIAR: 13989 | αMβ2:iC3b ectodomain<br>PDB:XXXX<br>EMDB:78992<br>EMPIAR: 13988 | αMβ2:LM2/1: C3d open I domain<br>PDB:XXXX<br>EMDB:78991<br>EMPIAR: 13990 |
|---|---|---|---|---|---|---|
| **Data collection and processing** | | | | | | |
| Magnification | 36000x | 36000x | 36000x | 36000x | 36000x | 36000x |
| Voltage (kV) | 200 | 200 | 200 | 200 | 200 | 200 |
| Electron exposure (e–/$Å^2$) | 50 | 50 | 50 | 50 | 50 | 50 |
| Defocus range (μm, nominal) | 1.2-1.8 | 1.2-1.8 | 1.2-1.8 | 1.2-1.8 | 1.2-1.8 | 1.2-1.8 |
| Pixel size (Å) | 1.122 | 1.122 | 1.122 | 1.122 | 1.122 | 1.122 |
| Symmetry imposed | C1 | C1 | C1 | C1 | C1 | C1 |
| Initial particle images (no.) | 2,231,528 | 2,738,648 | 283,225 | 5,233,335 | 2,455,858 | 3,893,223 |
| Final particle images (no.) | 385,054 | 234,821 | 92,482 | 188,443 | 261,123 | 83,742 |
| Map resolution (Å) | 3.52 | 3.09 | 3.10 | 2.76 | 3.62 | 3.33 |
| FSC threshold | 0.143 | 0.143 | 0.143 | 0.143 | 0.143 | 0.143 |
| Map resolution range (Å) | 2.9-53.0 | 2.6-26.7 | 2.6-36.3 | 2.5-7.2 | 3.1-13.1 | 3.0-47.2 |
| **Refinement** | | | | | | |
| Initial model used (Alphafold or PDB code) | Alphafold PDB: 9RM9 | Alphafold2 | αMβ2:LM2/1: NIF open I domain | Alphafold | αMβ2:NIF Ectodomain, PDB: 7AKK | Alphafold PDB: 4M76 |
| Model resolution (Å) | 3.52 | 3.09 | 3.10 | 2.76 | 3.61 | 3.33 |
| FSC threshold | 0.143 | 0.143 | 0.143 | 0.143 | 0.143 | 0.143 |
| Model resolution range (Å) | 2.9-53.0 | 2.6-26.7 | 2.6-36.3 | 2.5-7.2 | 3.1-13.1 | 3.0-47.2 |
| Model composition | | | | | | |
| Non-hydrogen atoms | 9302 | 6878 | 6932 | 6459 | 17224 | 7177 |
| Protein residues | 1165 | 877 | 884 | 829 | 2164 | 919 |
| Carbohydrates | 23 | 2 | 2 | 2 | 0 | 0 |
| *B* factors ($Å^2$) | | | | | | |
| Protein | 104.52 | 63.90 | 60.42 | 67.55 | 95.67 | 58.18 |
| Ligand | 117.97 | 144.73 | 111.75 | 115.06 | N/A | N/A |
| R.m.s. deviations | | | | | | |
| Bond lengths (Å) | 0.005 (0) | 0.003 (0) | 0.003 (0) | 0.005 (0) | 0.003 (0) | 0.003 (0) |
| Bond angles (°) | 0.736 (3) | 0.535 (1) | 0.599 (2) | 0.636 (3) | 0.657 (10) | 0.633 (0) |
| Validation | | | | | | |
| MolProbity score | 1.72 | 1.39 | 1.29 | 1.31 | 1.31 | 1.44 |
| Clashscore | 5.45 | 2.60 | 2.80 | 2.99 | 3.24 | 3.73 |
| Poor rotamers (%) | 1.1 | 1.71 | 0.26 | 0.55 | 1.11 | 0.51 |
| Ramachandran plot | | | | | | |
| Favored (%) | 94.20 | 97.01 | 96.58 | 96.58 | 97.12 | 95.94 |
| Allowed (%) | 5.63 | 2.99 | 3.31 | 3.42 | 2.88 | 4.06 |
| Disallowed (%) | 0.17 | 0 | 0.11 | 0.00 | 0.00 | 0.00 |

**Table S2.** A complete statistical analysis of all PAML models run for positive selection analyses shown in Figs. 1 and S2.

**Data S1.** The MUSCLE alignment file used to generate the phylogeny presented in Fig. 1A.

**Data S2.** The MUSCLE alignment file used to generate the phylogeny presented in Fig. 1B.

**Data S3.** The MUSCLE alignment file used to generate the phylogeny presented in Fig. S2D.

**Data S4.** A codon alignment file containing sequences used for PAML analyses, with headers provided to delineate different genes.
